# The Aha! experience signals ease, not accuracy

**DOI:** 10.64898/2026.12.03.771123

**Authors:** Sofija Todorova, Bernhard Hommel, Arvid Kappas, Radwa Khalil

**Affiliations:** School of Business, Social, and Decision Sciences, Constructor University, Bremen, Germany; Faculty of Psychology, Shandong Normal University, Jinan, China

**Keywords:** Insight, Aha! experience, false insight, metacognition, confidence, remote associates, creative problem solving, skin conductance, heart rate

## Abstract

The sudden feeling of insight is often taken as a sign of a correct solution. We tested this assumption in 64 students who solved compound remote associate problems while we recorded their electrodermal activity and electrocardiogram. After each response, participants reported whether they reached the solution through insight or analysis and rated their confidence, valence, and arousal. Insight responses were not more accurate than analytic responses, and most insight and analytic reports were associated with errors. Solutions that were reached more quickly and experienced as more pleasant were more often labeled as insight; accuracy did not predict this label. Confidence, rather than the solution route, was the primary predictor of correctness. Event-related skin-conductance and heart-rate responses were larger after correct solutions but did not differ by solution route. Insight reliability varied across individuals and academic disciplines, and accuracy depended on the preceding trial. The Aha! experience signals how easily a solution is reached, not how accurate it is. Self-reported insight should be validated, not assumed, as a marker of correct solutions. These findings call for validating the tasks used to study insight.

## Introduction

Creative problem solving often requires integrating distantly related information^1^. Compound remote associate (CRA) problems exemplify this process in a simplified form^2,3^. In these tasks, three cue words (for example, pine, crab, and sauce) are connected by a single solution word (apple). A sudden restructuring of the problem representation is referred to as insight, whereas a deliberate, stepwise search is termed analysis^3,4^. Insight is typically accompanied by the Aha! experience, marked by suddenness, ease, positive affect, and certainty^5,6^. This experience is often preceded by a burst of activity in the right anterior temporal lobe^3,7^.

A prevailing view is that insight leads to correct solutions. In CRA and similar tasks, insight solutions are more frequently correct than analytic ones^8,9^. One explanation is that analytic responses under time pressure involve more guessing^9^. Insight is believed to reflect an abrupt change in problem representation^10^, with feelings of closeness to the solution rising gradually during analysis and increasing suddenly before insight^11^. Yet the Aha! experience can accompany incorrect solutions and can even be induced artificially, causing unrelated statements to appear true^12,13^. Research on stumpers, riddles that elicit plausible but incorrect answers, has reexamined the accuracy effect^14^ and questioned whether correctness should define insight^15^. Studies of the accuracy effect employ various tasks, including CRA problems, classic insight problems, magic tricks, and stumpers. Report formats range from binary labels to graded and real-time ratings, and time limits vary^5,14,16,17^. Samples have often been drawn from psychology courses^18,19^, and whether the effect depends on the population tested has received little attention. The Aha! experience may function as a heuristic for selecting ideas, with reliability that depends on context^20^.

Metacontrol accounts provide a mechanistic and continuous view of the two routes. In these accounts, cognitive control fluctuates between more persistent and more flexible states. In persistent states, strong top-down control prioritizes goal-relevant information and selects among strongly competing alternatives. In flexible states, weaker and more remote information can influence processing, and alternatives compete only weakly^21–23^. CRA problems require flexible search to identify remote associates and persistent selection to eliminate candidates that do not fit all cues^24,25^. Insight and analysis may represent different trajectories within the same control space, rather than distinct mechanisms, although this view is debated^26^. This perspective predicts that the two routes differ in the subjective experience of solutions, rather than in their accuracy. It aligns with evidence that convergent and divergent thinking are associated with distinct control states and dopaminergic function^27–29^ and that individual metacontrol biases influence search strategies^30^. In computational models, remote association is critical for pattern completion and for inhibiting misleading initial associates^31,32^. The impasse that often precedes insight involves both cognitive and affective components^33^.

Affect is closely linked to these control dynamics^34^. Divergent and convergent thinking shift mood in opposite directions^35^, and the benefit of positive mood for creativity varies among individuals^36^. Insight solutions are experienced as more pleasant than analytic ones^17,37^, and positive affect facilitates insight^38,39^. The Aha! experience activates reward-related neural circuits^40,41^. Creative success and frustration modulate attention and arousal^42^. Insight may have autonomic correlates. Phasic skin-conductance responses (SCRs) occur following novel, intense, or significant events and habituate with repetition^43,44^. Heart rate varies across phases of creative problem solving^45^, and self-generated emotions produce measurable physiological responses^46^. Physiological signals do not map directly to subjective affect, as they partly reflect ongoing regulatory processes^47–49^.

We adapted the design of an Italian pilot study with a small sample (15 analyzed participants) but tested it in English, in a different laboratory, and with a different student population. The pilot predicted distinct electrodermal and cardiac changes for insight solutions compared to trials without a response^18^. The behavioral profile of insight in the present sample differed from that of the pilot, which led us to a more fundamental question: what does the feeling of insight track? A replication that fails to reproduce a finding can reveal the conditions under which it holds^50,51^ and point to the mechanism behind it^52^. We combined trial-wise reports of the solution route with ratings of confidence, valence, and arousal, as well as electrodermal activity (EDA) and electrocardiogram (ECG) recordings. This design tested, trial by trial, whether the insight label reflects the correctness of a solution or the ease of reaching it. Ease is defined as the fluency with which a solution comes to mind on a given trial^53,54^. We indexed it by solution speed, recorded before the route report, and secondarily by pleasantness, as fluent processing is experienced as positive^6,55^. The design further tested whether confidence and peripheral physiology convey accuracy information that the label does not capture. We examined the reliability of insight across individuals, throughout the task, and from trial to trial. As creative cognition is assumed to rely on similar mechanisms across individuals, we examined academic program only post hoc, as a potential source of variance between participants.

## Results

Figure 1 summarizes the task, the sample, and the levels of analysis.

**Fig. 1.**
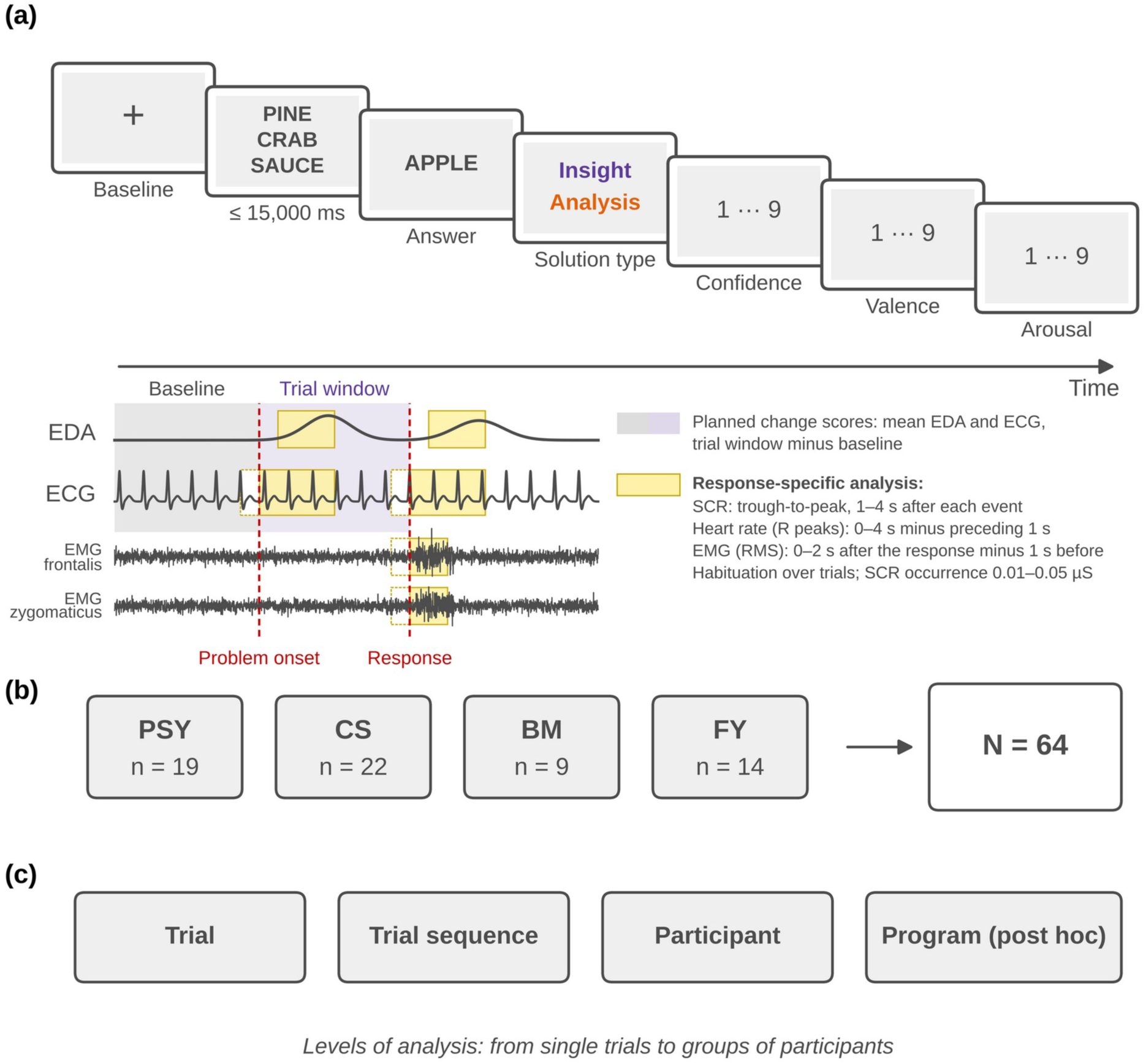
Task, sample, and analysis. (a) Trial sequence. After a baseline period, a compound remote associate (CRA) problem was presented for up to 15 seconds (s) (e.g., cues: pine, crab, and sauce; solution: apple). Participants pressed Enter when they had a solution, typed their answer, and indicated whether it emerged through insight (purple) or analysis (orange). They then rated their confidence, valence, and arousal; trials without a response proceeded directly to the affective ratings. We continuously recorded electrodermal activity (EDA), the electrocardiogram (ECG), and frontalis and zygomaticus electromyographic (EMG) activity, with hardware event markers at problem onset and response (red dashed lines). In the planned analysis, we used mean EDA and ECG values during the baseline window (gray) and the trial window (purple) to calculate trial-wise change scores. In the response-specific analysis (yellow), we scored skin-conductance responses (SCRs) 1–4 s after each event and measured heart rate from the R peaks 0–4 s after each event, relative to the preceding second (dashed boxes). We scored EMG 0–2 s after the response, relative to the preceding second. Durations are not drawn to scale. (b) Participants per academic program (PSY, psychology; CS, computer science; BM, business and management; FY, foundation year) and the final sample. (c) Levels of analysis, from single trials to trial sequences, participants, and programs.

Participants solved CRA problems while we recorded EDA and ECG (Fig. 1). After each response, they reported their solution route and rated their confidence, valence, and arousal (Fig. 1a). The final sample comprised 64 participants from four academic programs (Fig. 1b). We analyzed data at the single-trial, trial-sequence, participant, and academic-program levels (Fig. 1c).

### Insight was frequent but not more accurate

Figure 2 compares insight and analytic responses across behavior, self-reported ratings, and peripheral physiology measures.

**Fig. 2.**
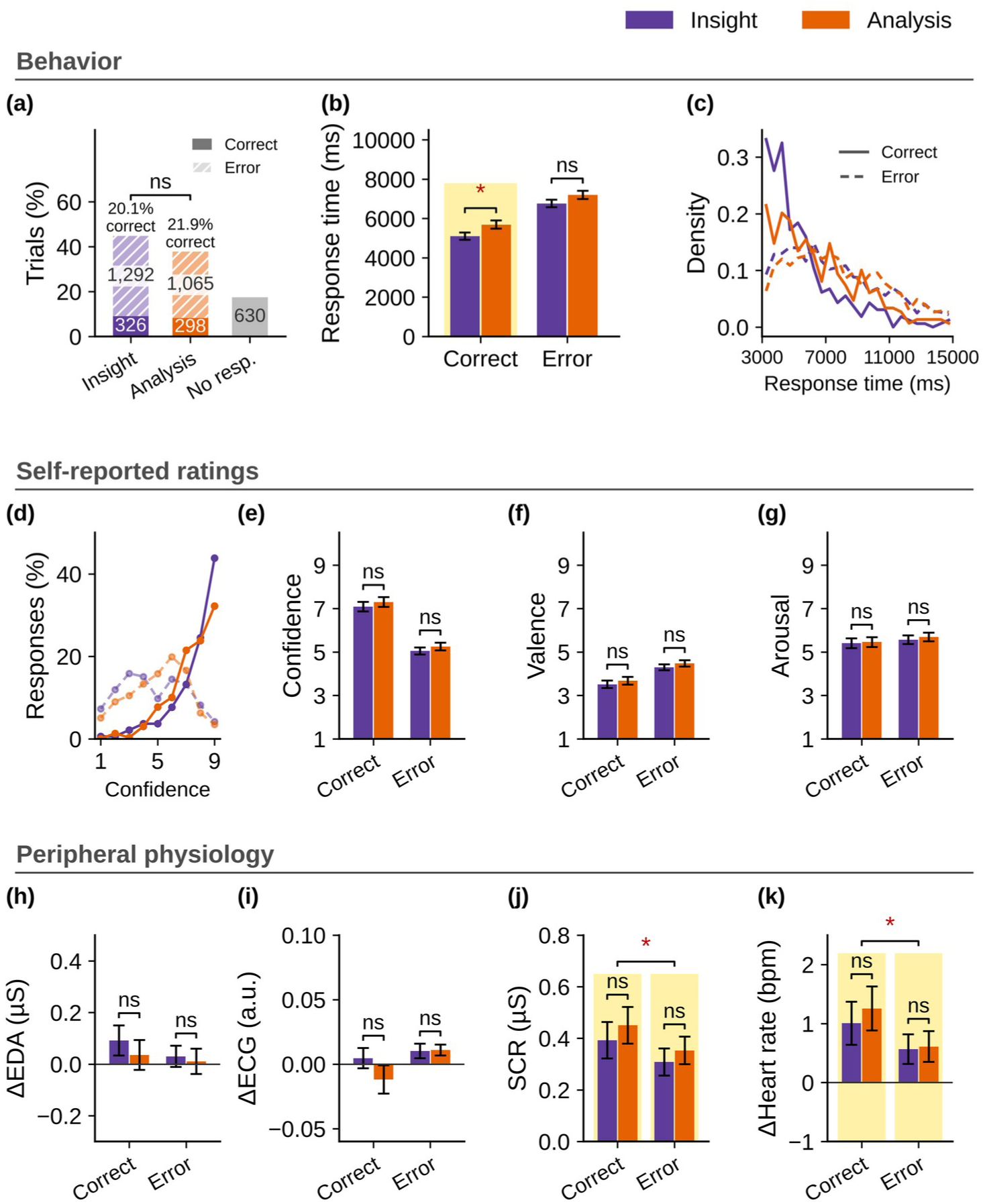
Behavioral outcomes, self-reported ratings, and peripheral physiological measures for insight and analytic responses. (a) Proportion of trials classified as insight responses (purple), analytic responses (orange), or unanswered (grey). Solid segments indicate correct responses, while hatched segments represent errors; numbers indicate trial counts, and labels above the bars show the percentage of correct responses (insight versus analytic); generalized estimating equations (GEE), odds ratio (OR) 0.97, *P* = 0.872 (ns, not significant). (b) Response time (geometric mean in milliseconds, ms). (c) Distribution of response times for correct responses (solid) and errors (dashed). (d) Distribution of confidence ratings for correct responses (solid) and errors (dashed). (e) Confidence. (f) Valence (lower values indicate more pleasant states). (g) Arousal. (h) Electrodermal activity (EDA) change from baseline (ΔEDA; microsiemens, µS; 2,929 trials, 63 participants). (i) Electrocardiogram (ECG) signal change from baseline (ΔECG; arbitrary units, a.u.; 2,824 trials, 61 participants). (j) Skin-conductance response (SCR) amplitude after the solution (µS; 2,931 trials, 63 participants). (k) Heart-rate change after the solution relative to the preceding second (ΔHeart rate; beats per minute, bpm; 2,688 trials, 57 participants). Panels **b** and **e**–**g** present linear mixed-effects estimates ± standard error (s.e.) for correct responses and errors, adjusted for difficulty and program, from models with participant-specific route and accuracy effects (random slopes); panels **h** and **i** present regression estimates with participant-clustered s.e.; panels **j** and **k** present linear mixed-effects estimates ± s.e. from the response-specific analysis. Asterisks indicate route effects with Holm-corrected *P* values (*P*_Holm_): \**P*_Holm_ < 0.05. In panels j and k, wide brackets indicate the difference between correct responses and errors (\**P* < 0.05). Supplementary Tables 1 and 2 provide full estimates. Yellow shading highlights statistically significant comparisons.

Participants completed an average of 56.4 ± 10.8 trials (range 29–71), with correct solutions on 17.3% of trials, errors on 65.3%, and no response on 17.4% (mean accuracy per participant, 18.5%; standard deviation (s.d.), 16.4%; Fig. 2a). Accuracy declined from easy to medium problems (odds ratio (OR) 0.51, 95% confidence interval (CI) 0.42–0.62) and further decreased for hard problems (OR 0.38, 95% CI 0.28–0.51; Wald χ^2^(2) = 54.4, *P* < 0.001). Insight was reported in 54.3% of responses. Accuracy was similar for insight and analytic responses (326 of 1,618, 20.1%, versus 298 of 1,363, 21.9%; Fig. 2a). This similarity persisted in generalized estimating equations (GEE) adjusted for difficulty and program (OR 0.97, 95% CI 0.69–1.36, *P* = 0.872) and without program adjustment (*P* = 0.854). An equivalence test indicated that any difference was smaller than a small effect (bounds, OR 0.60–1.68; 90% CI 0.73–1.29; *P* = 0.003). Confidence predicted accuracy similarly for both response types (OR per scale point 2.04, 95% CI 1.79–2.33; interaction *P* = 0.985).

### Insight solutions were faster, but their affective profile varied between participants

Linear mixed-effects models for response time, confidence, valence, and arousal included route, accuracy, their interaction, difficulty, and program, with participant-specific random slopes for route, accuracy, and their interaction (Fig. 2b, e–g and Supplementary Table 1)^56^. Correct responses were completed more quickly (b = −0.26 log milliseconds (ms), 95% CI −0.31 to −0.22), associated with higher confidence (b = 2.04, 95% CI 1.71–2.37), and rated as more pleasant (b = −0.79, 95% CI −1.01 to −0.57) compared to errors (all *P* < 0.001). Arousal did not significantly differ between correct responses and errors (b = −0.20, 95% CI −0.45 to 0.05, *P* = 0.130).

Correct insight solutions were completed more quickly than correct analytic solutions (5,100 versus 5,684 ms; Holm-corrected *P* (*P*_Holm_) = 0.025; Fig. 2b). No significant differences were observed in pleasantness (model estimates ± standard error (s.e.), 3.51 ± 0.17 versus 3.67 ± 0.18; Fig. 2f), arousal (5.40 ± 0.23 versus 5.46 ± 0.23; Fig. 2g), or confidence (7.08 ± 0.22 versus 7.30 ± 0.23; Fig. 2e; all *P*_Holm_ = 0.98). Insight errors were faster than analytic errors before correction (6,758 versus 7,195 ms; *P* = 0.022, *P*_Holm_ = 0.089) and did not differ in confidence, valence, or arousal (all *P*_Holm_ = 0.57). In models with random intercepts only, correct insight solutions appeared more pleasant and calmer (both *P*_Holm_ ≤ 0.008). These differences disappeared when the models accounted for participant-specific route effects (Supplementary Table 1). The magnitude and direction of affective route effects varied substantially between participants (see Individual differences shaped the reliability of insight).

The route × accuracy interaction was not significant for any measure (all *P* ≥ 0.23), and academic program did not predict any of the four measures (all *P* ≥ 0.11). Correct insight responses clustered at short response times and high confidence, whereas errors of both routes spread across the response window and the middle of the confidence scale (Fig. 2c, d).

### Peripheral physiology did not differentiate the routes

We computed EDA and ECG as changes from a pre-trial baseline (Fig. 2h, i). As participant-level variance was negligible, we used regression models with participant-clustered s.e. EDA change did not differ by route (*b* = 0.02 µS, 95% CI −0.07 to 0.11, *P* = 0.675; Fig. 2h), accuracy (*P* = 0.705), or their interaction (*P* = 0.658). ECG change did not differ by route (*P* = 0.896; Fig. 2i). It did not differ reliably between correct responses and errors after Holm correction across the two signals (*b* = −0.023, 95% CI −0.044 to −0.002; *P*_Holm_ = 0.069). Neither signal differed between responded and unanswered trials (both *P* ≥ 0.163) or covaried with trial-wise valence or arousal (all *P* ≥ 0.250).

A response-specific re-analysis of the raw recordings confirmed these results (Fig. 2j, k and Supplementary Table 2). SCRs after problem onset and after the solution habituated over the course of the task (*P* = 0.004 and *P* < 0.001) but did not differ between insight and analytic responses (both *P* ≥ 0.33). In contrast, SCRs after the solution were larger for correct responses than for errors (b = 0.13, 95% CI 0.01 to 0.26, *P* = 0.042). Heart rate showed the same pattern (b = 0.61 beats per minute, 95% CI 0.11 to 1.11, *P* = 0.016; 57 participants). These models included participant-specific route and accuracy slopes. Both accuracy effects survived Holm correction across the two signals (*P*_Holm_ = 0.042 and 0.033) and crossed random effects for triplets (Supplementary Results). Adjusting for confidence removed the SCR effect (*P* = 0.115) but not the heart-rate effect (*P* = 0.018). The heart-rate effect persisted when we added response speed (b = 0.71 beats per minute, 95% CI 0.16 to 1.26, *P* = 0.011). As both windows overlapped with typing, we added the length of the typed answer to both models. Correct answers were shorter than errors (4.3 versus 5.7 characters), and neither accuracy effect weakened (SCR, *b* = 0.15, 95% CI 0.03 to 0.28, *P* = 0.019; heart rate, *b* = 0.59 beats per minute, 95% CI 0.09 to 1.10, *P* = 0.022). Frontalis and zygomaticus electromyographic (EMG) activity did not differ by route or accuracy (all *P* ≥ 0.10). Because typing followed every response, motor activity was common to all route and accuracy contrasts. Program moderated neither physiological effect (Supplementary Table 3). Within each academic program, neither SCR nor heart rate differed between routes (all *P*_Holm_ ≥ 0.42).

### The dissociation held across difficulty levels and analytic choices

Figure 3 shows that this pattern held across all difficulty levels.

**Fig. 3.**
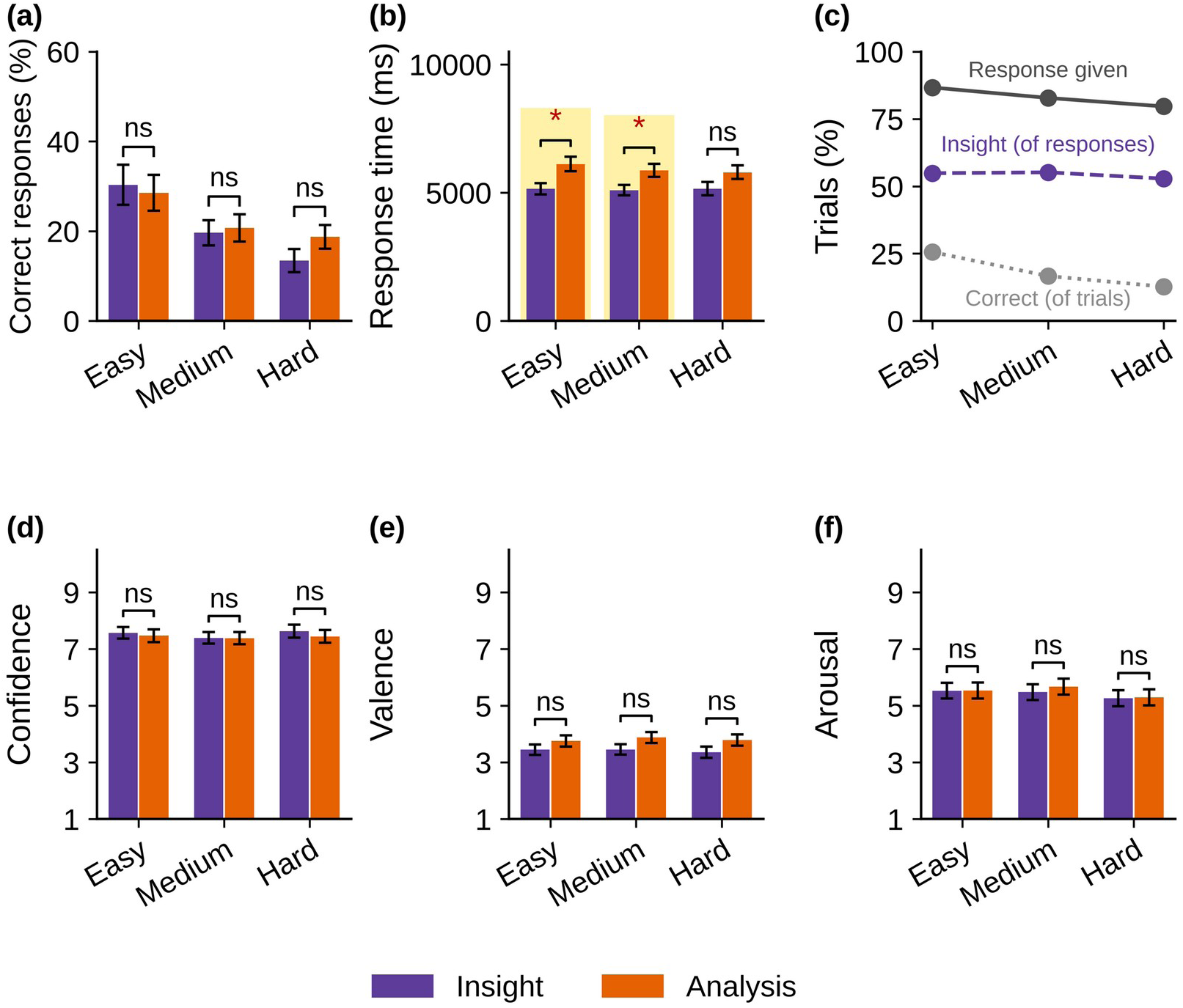
Insight and analysis at each difficulty level. (a) Percentage of correct insight (purple) and analytic (orange) responses (± standard error (s.e.), clustered by participant); route did not interact with difficulty (*χ*^2^(2) = 3.90, *P* = 0.142). (b) Response time of correct responses (geometric mean in milliseconds, ms). (c) Percentage of trials with a response, of responses reported as insight, and of correct trials for easy, medium, and hard problems. (d–f) Confidence, valence, and arousal for correct responses. Values in **b** and **d**–**f** are model estimates of correct responses ± s.e. from linear mixed-effects models with participant-specific route slopes. Brackets show route effects from generalized estimating equations (GEE; a) or these models (b, d–f), adjusted for program and Holm-corrected across the three levels (*P*_Holm_; Supplementary Table 4): \**P*_Holm_ < 0.05; ns, not significant. Yellow shading highlights statistically significant comparisons.

Insight and analytic responses did not differ in accuracy at any level (route × difficulty, χ^2^(2) = 3.90, *P* = 0.142; Fig. 3a and Supplementary Table 4). Correct insight solutions were faster for easy and medium problems (*P*_Holm_ = 0.015 and 0.026) but not reliably for hard problems (*P*_Holm_ = 0.072; Fig. 3b). The share of insight reports did not vary with difficulty (Fig. 3c) or with the normative solution rate of a problem (OR 1.02 per s.d., 95% CI 0.95–1.10, *P* = 0.604). Confidence, pleasantness, and arousal did not differ between routes at any level (all *P*_Holm_ ≥ 0.21; Fig. 3d–f). The null result for accuracy was robust to analytic choices (Supplementary Results). Full Bayesian mixed models with crossed random effects for participants and triplets and participant-specific route slopes favored the absence of a route effect under each of three priors (Bayes factor in favor of no effect, BF_01_ = 2.0– 6.7). The posterior probability that insight was more accurate was 0.21 (Supplementary Table 5). A separate sensitivity analysis that included the 660 responses faster than 3 seconds (s), most of which were reported as insight, did not alter this result (OR 1.10, 95% CI 0.75–1.61, *P* = 0.619). It reproduced the speed, label, confidence, program, and sequential effects. It did not reproduce the association between insight frequency and the insight advantage or the decline of insight accuracy over the task (Sensitivity analysis 1; Supplementary Fig. 1 and Supplementary Table 6). Alternative estimates of problem difficulty, the exclusion of early trials, and a restriction to confident responses led to the same conclusion (Supplementary Table 7), as did all 60 specifications that combined these choices (OR 0.86–1.14; Supplementary Fig. 2)^57,58^. Low overall accuracy did not mask an insight advantage: in the better-performing half of participants, whose accuracy matched the normative rate^2^, insight and analytic responses had similar accuracy (39.5% versus 39.9%; Supplementary Table 8).

### Confidence, not the solution route, tracked correctness

Insight reports should rarely accompany errors and should convey accuracy information beyond confidence—neither prediction held. False insights, that is, insight reports accompanying an error, occurred on 79.9% of insight responses, a rate similar to that of errors among analytic responses (78.1%). High confidence (7–9) accompanied 25.6% of insight errors and 26.4% of analytic errors (OR 1.08, 95% CI 0.69–1.69, *P* = 0.725). Figure 4 tests two predictions that follow if the feeling of insight tracks correctness.

**Fig. 4.**
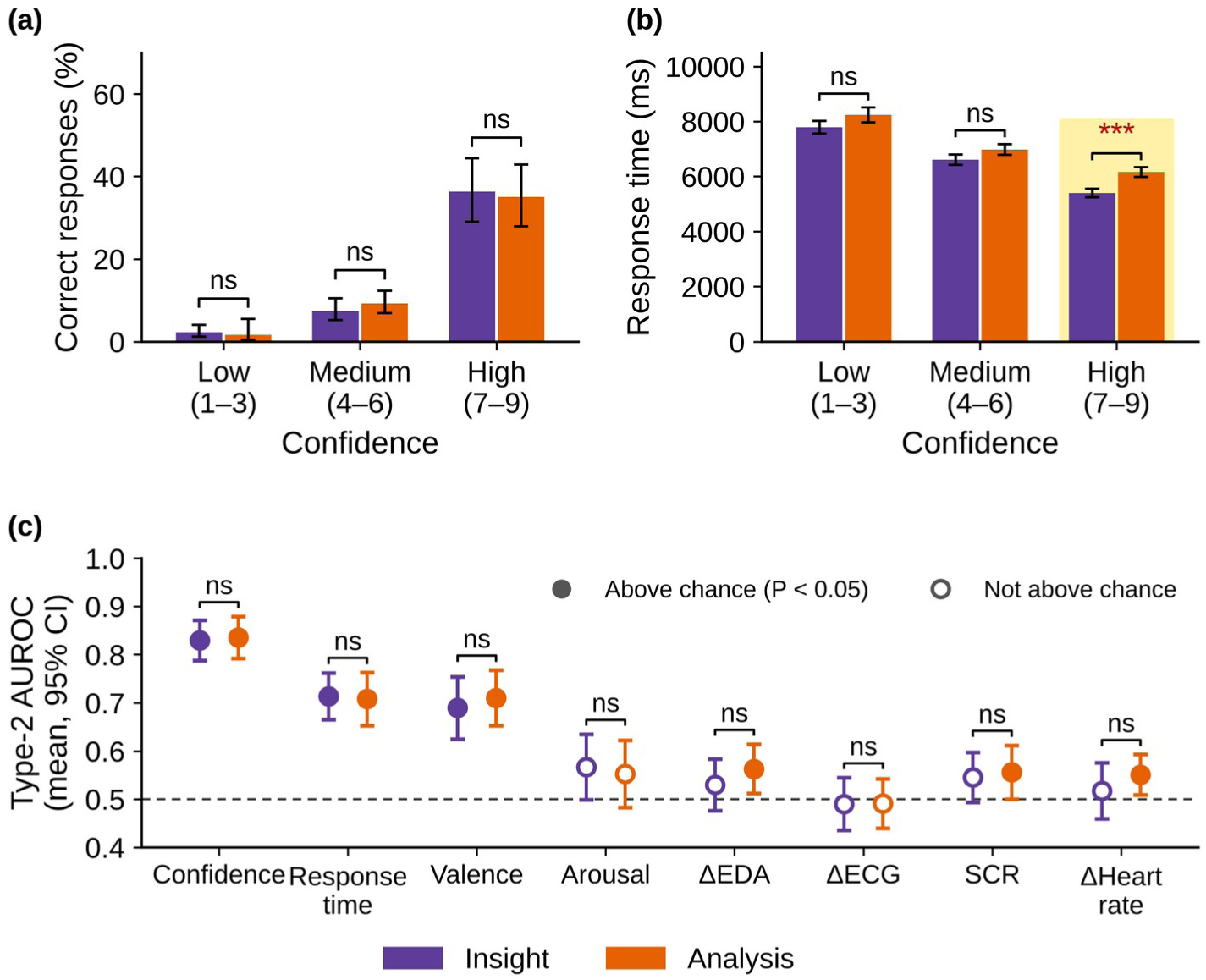
Confidence, response time, and cues to correctness. (a) Model-estimated percentage of correct responses for insight (purple) and analytic (orange) responses at low (1–3), medium (4–6), and high (7–9) confidence (generalized estimating equations (GEE) adjusted for difficulty and program; error bars, 95% confidence interval (CI)). (b) Response time at each confidence level (geometric mean in milliseconds, ms; linear mixed-effects model estimates ± standard error (s.e.), adjusted for accuracy and difficulty, with participant-specific route and accuracy slopes). (c) Type-2 area under the receiver operating characteristic curve (AUROC) for confidence, response time (faster responses considered correct), valence, arousal, electrodermal activity (EDA) change (ΔEDA), electrocardiogram (ECG) change (ΔECG), and the skin-conductance response (SCR) amplitude and heart-rate change (ΔHeart rate) after the solution (larger responses considered correct; response-specific analysis). Points represent means and 95% CI across participants with at least two correct responses and two errors per route (insight, *n* = 37–43; analysis, *n* = 35–39). The dashed line indicates chance (0.5). Filled symbols denote AUROCs above chance, and open symbols denote AUROCs that did not differ from chance (one-sample *t*-tests, *P* < 0.05; Supplementary Table 9). Brackets compare the two routes (Holm correction within confidence levels in (a) and (b); paired *t*-tests in (c)); ns, not significant: \**P* < 0.05; \*\**P* < 0.01; \*\*\**P* < 0.001; ns, not significant. Yellow shading highlights statistically significant comparisons.

Accuracy depended on confidence rather than on the solution route (Fig. 4a). High-confidence responses (7–9) were more likely to be correct than low-confidence responses (1–3; OR 32.5, *P* < 0.001). At each confidence level, accuracy did not differ between insight and analytic responses (low, 2.3% versus 1.6%; medium, 7.5% versus 9.3%; high, 36.4% versus 35.0%; all *P*_Holm_ ≥ 0.584; route × confidence, χ^2^(2) = 0.36, *P* = 0.834). Insight responses were faster than analytic responses at high confidence (5,397 versus 6,157 ms; *P*_Holm_ < 0.001). This difference was not reliable at low (7,791 versus 8,239 ms; *P*_Holm_ = 0.084) or medium confidence (6,609 versus 6,977 ms; *P*_Holm_ = 0.071; route × confidence, χ^2^(2) = 7.10, *P* = 0.029; Fig. 4b).

The type-2 area under the receiver operating characteristic curve (AUROC) represents the probability that a randomly selected correct response has a higher cue value than a randomly selected error (chance, 0.5)^59^. Confidence was a strong discriminator for both insight (AUROC = 0.83, 43 participants) and analytic responses (0.84, 39 participants; both *P* < 0.001), with no significant difference between routes (*P* = 0.894; Fig. 4c). Response time (0.71 for both routes) and valence (insight, 0.69; analysis, 0.71) discriminated above chance (all *P* < 0.001). Response time was a weaker cue than confidence (pooled over routes, 0.70 versus 0.83; paired *t*(49) = 7.33, *P* < 0.001). Arousal and ECG change did not discriminate above chance (all *P* ≥ 0.055). EDA change and the SCR and heart-rate responses after the solution discriminated weakly, and only for analytic responses (AUROC 0.55–0.56; Fig. 4c and Supplementary Table 9). No cue differed significantly between routes (all *P* ≥ 0.090), and a trial-level model of all 64 participants confirmed this (route × cue interactions, all *P* ≥ 0.102; Methods). In a trial-level model including all three ratings, only confidence predicted accuracy (OR per scale point 2.15, 95% CI 1.86–2.48, *P* < 0.001; valence and arousal, both *P* ≥ 0.512). Response time contributed a modest independent effect (OR 0.77 per within-participant s.d., *P* < 0.001).

### Ease, not accuracy, predicted the feeling of insight

To identify what predicts an insight report, we modeled the reported route on each trial (Supplementary Fig. 3). Predictors included response speed, confidence, valence, arousal, and accuracy, each standardized within participants. The model included random intercepts for participants and triplets and participant-specific slopes for each cue^56,60^. Faster (OR 1.41 per within-participant s.d., 95% CI 1.23–1.62, *P* < 0.001) and more pleasant solutions (OR 1.38, 95% CI 1.06– 1.79, *P* = 0.017) were more often reported as insight. Arousal did not predict the report (OR 0.92, 95% CI 0.82–1.04, *P* = 0.174). At a given speed, insight reports carried lower confidence (OR 0.66, 95% CI 0.48–0.91, *P* = 0.012). Accuracy alone did not predict an insight report (OR 0.84, 95% CI 0.57–1.23, *P* = 0.379). With the cues held constant, correct responses were less often reported as insight (OR 0.66, 95% CI 0.49–0.89, *P* = 0.007). Speed predicted insight among errors alone (OR 1.37, *P* < 0.001) and among correct responses alone (OR 1.55, *P* = 0.025). Pleasantness predicted insight among correct responses (OR 3.55, *P* = 0.006) but not reliably among errors (OR 1.19, *P* = 0.062). The feeling of insight followed the speed of reaching a solution, whether or not the solution was correct, and the pleasantness of correct solutions^6^.

### Individual differences shaped the reliability of insight

Figure 5 shows how insight reliability differed between participants.

**Fig. 5.**
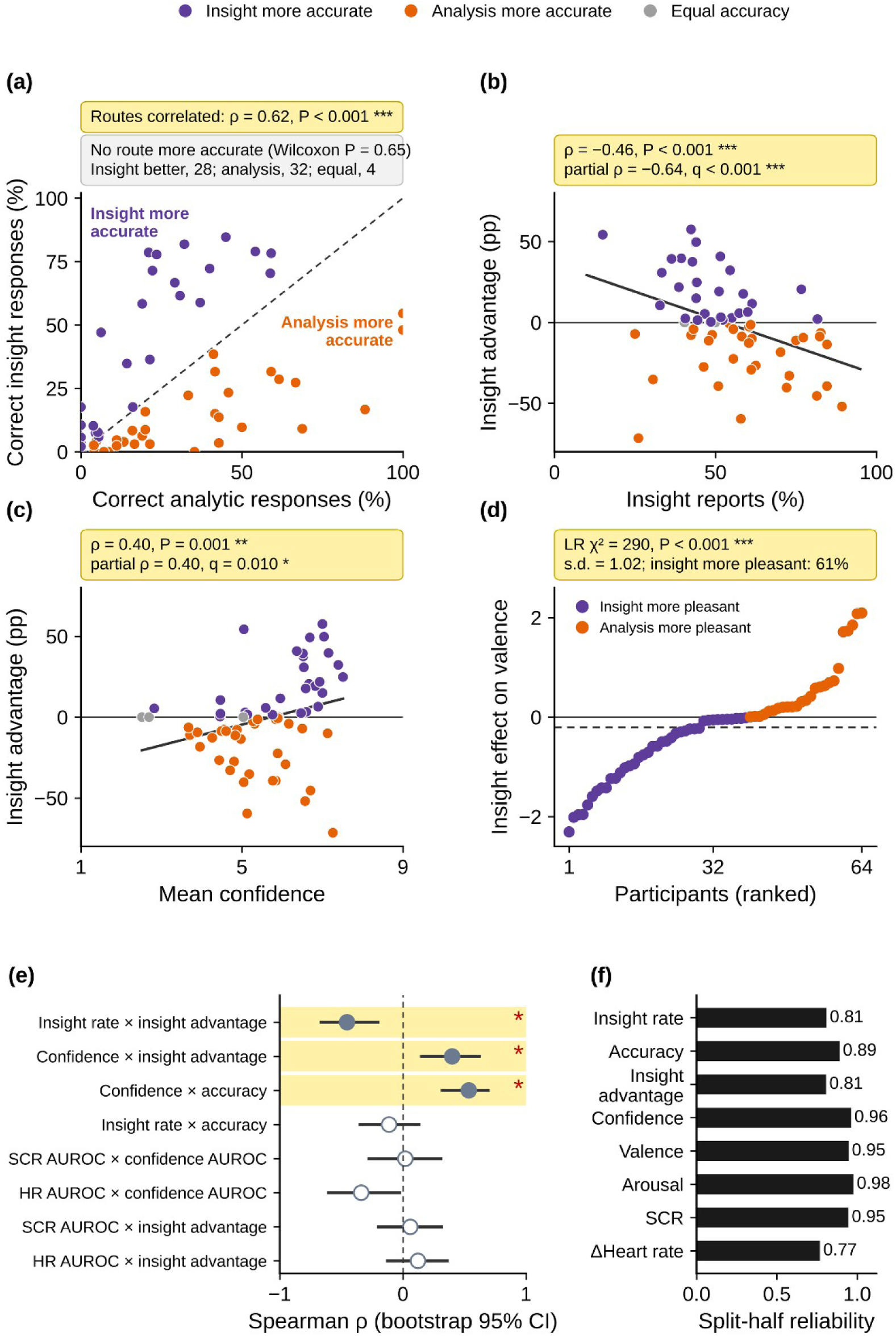
Individual differences in the reliability of insight. (a) Accuracy of each participant’s insight responses (y-axis) relative to the same participant’s analytic responses (x-axis; *n* = 64). Each dot represents one participant. Dots above the dashed diagonal (purple) mark participants who were more accurate with insight; dots below it (orange) mark participants who were more accurate with analysis; and grey dots mark equal accuracy (same colors in b and c). Neither route was more accurate across participants (Wilcoxon signed-rank test; 28 versus 32 participants), and participants who were accurate with one route were accurate with the other (Spearman ρ). (b) Percentage of insight reports in relation to the insight advantage (accuracy of insight minus accuracy of analytic responses, percentage points (pp)). (c) Mean confidence in relation to the insight advantage. Lines in **b** and **c** represent least-squares fits. (d) Participant-specific effects of insight on valence (random slopes, ranked); negative values (purple) indicate more pleasant ratings for insight and positive values (orange) indicate more pleasant ratings for analysis; the dashed line indicates the mean effect. Panels **a**–**d** report test statistics (*n* = 64): Spearman *ρ* with *P*; partial *ρ* controlling for program with false-discovery-rate *q*; Wilcoxon signed-rank test in **a**; and the standard deviation (s.d.) of the random slopes with the likelihood-ratio (LR) test in d. (e) Spearman correlations between participant-level measures with bootstrap 95% confidence intervals (CI; 5,000 participant resamples); filled symbols, yellow bands, and red asterisks mark correlations whose interval excludes zero and that remain significant after Holm correction. The interval for the correlation between the heart-rate and confidence type-2 areas under the receiver operating characteristic curve (AUROCs) excluded zero, but the correlation did not survive Holm correction (Holm-corrected *P* = 0.059; open symbol). Skin-conductance response (SCR) and heart-rate (HR) AUROCs refer to the responses after the solution, pooled over routes (SCR, 56 participants; HR, 51 participants). (f) Split-half reliability of participant-level measures (odd versus even trials, Spearman–Brown corrected), including the mean SCR and heart-rate (ΔHeart rate) responses after the solution. Yellow boxes (a–d) indicate statistically significant results, and grey boxes indicate non-significant results. \**P* < 0.05; \*\**P* < 0.01; \*\*\**P* < 0.001; ns, not significant.

Insight and analytic accuracy were correlated across participants (ρ = 0.62, *P* < 0.001), and neither route demonstrated superior accuracy (25.0% versus 26.1%; Wilcoxon *P* = 0.65; insight was more accurate for 28 participants, analysis for 32, and both routes equally for 4; Fig. 5a). Insight reports comprised 15% to 89% of responses, and the individual insight advantage (insight minus analytic accuracy) ranged from −72 to +58 percentage points. Participants who reported insight more frequently exhibited a smaller insight advantage (ρ = −0.46, *P* < 0.001; controlling for program, ρ = −0.64, *q* < 0.001; Fig. 5b), but not lower overall accuracy (ρ = −0.11, *P* = 0.375). Participants with higher confidence demonstrated a greater insight advantage (ρ = 0.40, *P* = 0.001; controlling for program, *q* = 0.010; Fig. 5c). The affective impact of insight varied across participants (random-slope s.d. = 1.02 scale points; likelihood-ratio χ^2^ = 289.7, *P* < 0.001; Fig. 5d), with 61% of participants rating insight as more pleasant. Response time and arousal showed comparable heterogeneity (both *P* < 0.001; Supplementary Fig. 4).

Both associations remained robust under bootstrapping and in trial-level models that did not use difference scores (Fig. 5e and Supplementary Table 10). These associations exceeded a permutation null in which route labels were shuffled within each participant, preserving individual insight rates and accuracy. This shuffling produced correlations between −0.25 and 0.28 (95% range; insight frequency, *P* < 0.001; confidence, *P* = 0.001; 10,000 permutations). Participants whose SCR or heart rate tracked accuracy did not exhibit greater metacognitive sensitivity, and neither physiological AUROC was associated with the insight advantage (Fig. 5e). Participant-level measures demonstrated high reliability (split-half reliability, 0.77–0.95; Fig. 5f and Supplementary Results). Stable differences between participants accounted for 59% of the variance in arousal and 39% in valence, but only 11% of the variance in the tendency to report insight (Supplementary Fig. 4).

### Performance depended on trial position and on the preceding trial

Figure 6 depicts changes in performance throughout the task and across consecutive trials.

**Fig. 6.**
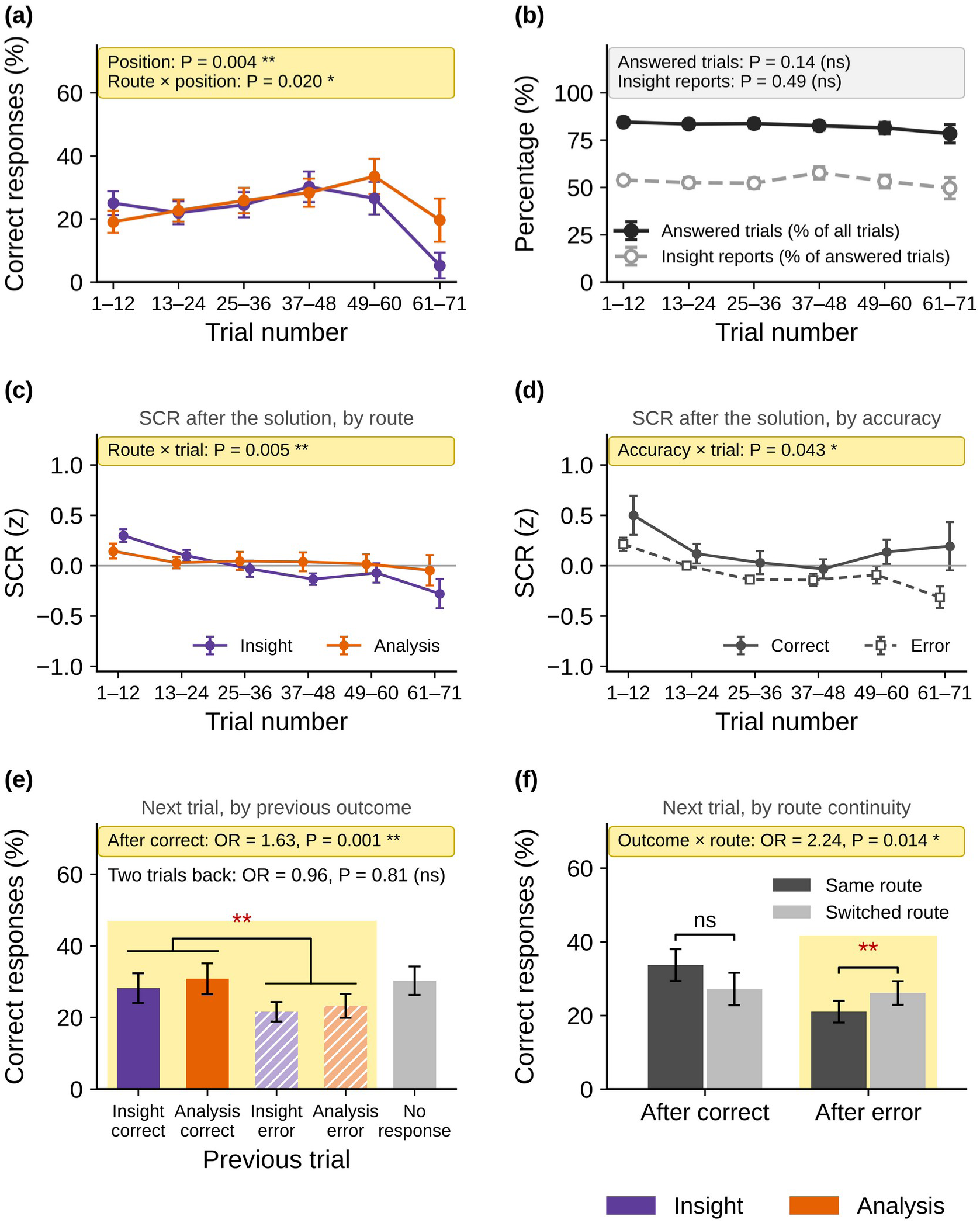
Trial position and sequential effects. (a) Percentages of correct insight (purple) and analytic (orange) responses across blocks of 12 trials within each participant’s task (trials 61–71 include 32 participants). Odds ratios (ORs) are per standard deviation (s.d.) of trial position (logistic generalized estimating equations, GEE). (b) Percentage of all trials that received an answer (answered trials; black solid line, filled circles) and percentage of answered trials reported as insight (insight reports; grey dashed line, open circles). (c, d) Skin-conductance response (SCR) amplitude after the solution (log-transformed, standardized within participants) across blocks of 12 trials by route (c) and by accuracy (d); annotations test the interaction of route (**c**) or accuracy (**d**) with trial position (regression with participant-clustered standard errors, adjusted for difficulty). (e) Accuracy on trial *n* by the outcome of the preceding trial (hatched bars, errors; grey, no response). The bracket compares preceding correct responses with errors (GEE adjusted for the participant’s accuracy on all other trials, difficulty, and trial position). (f) Accuracy on trial *n* when participants kept (dark grey) or switched (light grey) the route of the preceding trial. Brackets compare staying with switching; the annotation tests the previous outcome by route continuity interaction. Values are participant means ± standard error of the mean (s.e.m.). Yellow boxes and shading indicate statistically significant results, and grey boxes indicate non-significant results. \**P* < 0.05; \*\**P* < 0.01; \*\*\**P* < 0.001; ns, not significant. Effects marked with a single asterisk did not survive false-discovery-rate correction across the 18 time and sequence tests.

Each participant received the problems in a different random order (verified for the 63 participants with available trial-level logs; Methods). The distribution of difficulty levels was similar across each third of the task (easy, 22–24%; medium, 39–42%; hard, 34–38% of analyzed trials).

Overall accuracy increased over the course of the task (OR 1.14 per s.d. of trial position, 95% CI 1.04–1.25, *P* = 0.004; Fig. 6a). In contrast, insight accuracy declined relative to analytic accuracy as the task progressed (route × position, OR 0.81, *P* = 0.020). It decreased from 25.0% versus 19.1% in the first 12 trials to 5.3% versus 19.6% in trials 61–71 (32 participants). Response rates, insight frequency, and response times remained stable (all *P* ≥ 0.140; Fig. 6b). The pleasantness difference between insight and analytic responses decreased over the task (b = 0.09, *P* = 0.031). SCRs after insight solutions were larger than those following analytic solutions in the first 24 trials (b = 0.13, within-participant s.d., *P* = 0.028) but habituated more rapidly (route × trial, *b* = −0.11, *P* = 0.005; Fig. 6c). The SCR difference between correct responses and errors increased over the task (accuracy × trial, *b* = 0.10, *P* = 0.043; Fig. 6d). Skin-conductance and heart-rate responses at problem onset habituated over the task, as expected for orienting responses^43,44^ (Supplementary Fig. 5a, b). We tested the pilot study’s contrast at the trial level. Neither the planned EDA and ECG change scores nor the SCR and heart-rate responses after problem onset predicted insight relative to unanswered trials or analytic responses (all *P* ≥ 0.153; Supplementary Results).

The outcome of the preceding trial was associated with accuracy (Fig. 6e). After a correct response, the next response was more likely to be correct, whether through insight or analysis (OR 1.63, 95% CI 1.20–2.19, *P* = 0.001). The model accounted for each participant’s accuracy on all other trials, difficulty, and trial position. The outcome two trials back did not affect accuracy (*P* = 0.81). The route itself did not persist across trials (*P* = 0.21), yet route continuity was associated with accuracy (Fig. 6f). After an error, switching routes was followed by higher accuracy than staying (16.6% versus 12.1%; OR for staying 0.64, 95% CI 0.49–0.85, *P* = 0.002). After a correct response, staying with the same route was not followed by higher accuracy (*P* = 0.194; previous outcome × route continuity, OR 2.24, *P* = 0.014). Participants did not switch routes more frequently after errors than after correct responses (43.6% versus 44.9%, *P* = 0.62). Physiological responses did not carry over between trials (all *P* ≥ 0.164; Supplementary Results). We added these time- and sequence-based analyses after collecting the data. Across the 18 tests reported in this section, four effects survived false-discovery-rate correction (q ≤ 0.024): accuracy increased over the task, SCRs habituated faster after insight, accuracy was higher after a correct response, and accuracy was higher after switching routes following an error. The remaining effects with *P* < 0.05 (*q* = 0.052–0.086) did not survive this correction.

### Academic program moderated the accuracy and phenomenology of insight

Academic program accounted for 39.6% of the between-participant variance in accuracy (Wald χ^2^(3) = 134.8, *P* < 0.001) and 11.9% of the variance in insight reports (χ^2^(3) = 6.9, *P* = 0.075). Figure 7 compares insight and analytic responses within each academic program in accuracy, response time, self-reported ratings, and physiology.

**Fig. 7.**
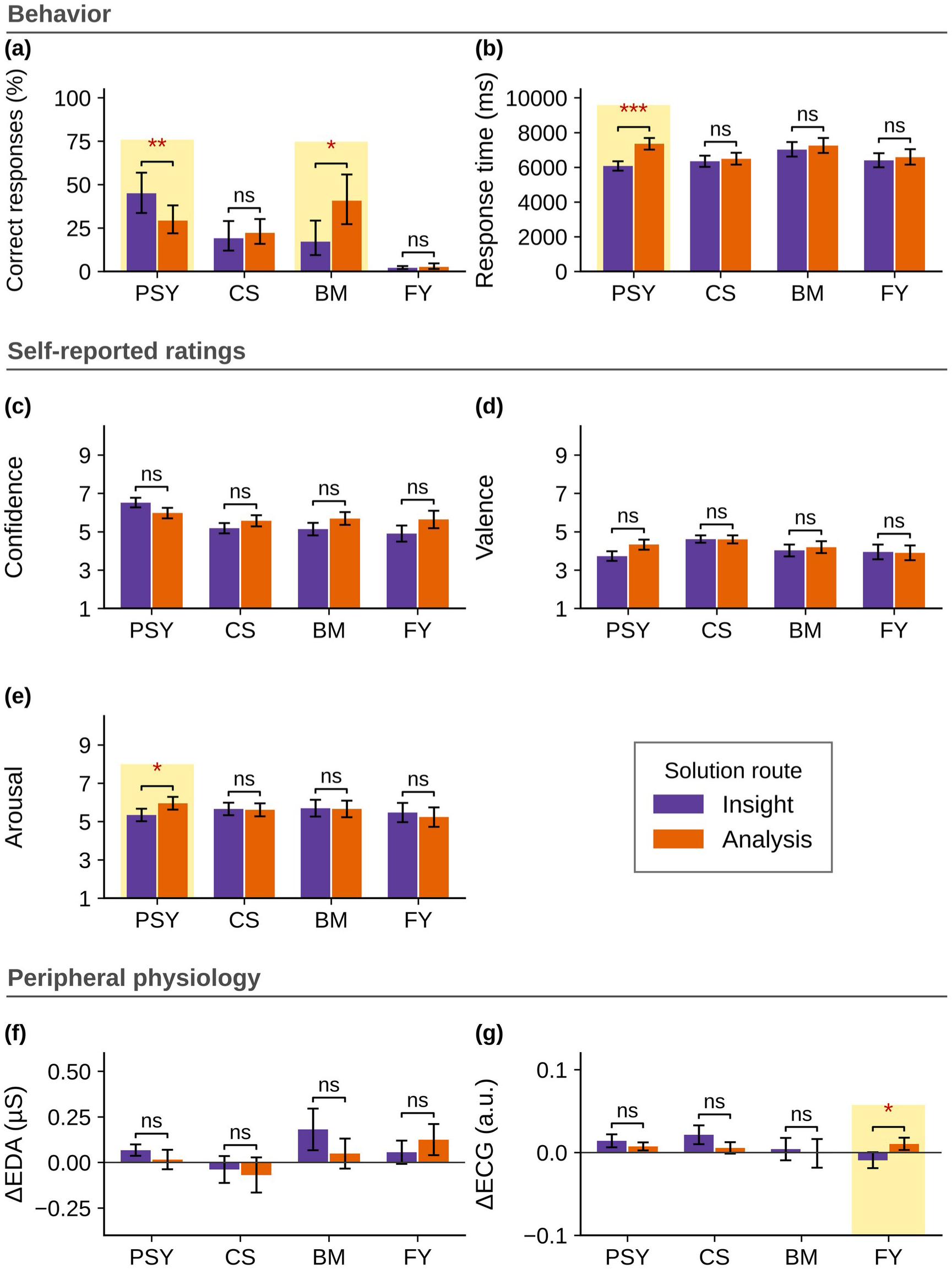
Insight and analytic responses across academic programs. Panels are presented in the same order as in Fig. 2 for psychology (PSY; *n* = 19), computer science (CS; *n* = 22), business and management (BM; *n* = 9), and foundation year (FY; *n* = 14) students, displaying insight (purple) and analytic (orange) responses. (a) Model-estimated percentage of correct responses, adjusted for difficulty (error bars represent 95% confidence intervals, CI). (b) Response time (geometric mean in milliseconds, ms). (c) Confidence (scale 1–9). (d) Valence (scale 1–9; lower values indicate more pleasant states). (e) Arousal (scale 1–9). (f) Electrodermal activity (EDA) change (ΔEDA; microsiemens, µS). (g) Electrocardiogram (ECG) change (ΔECG; arbitrary units, a.u.). For panels (b–g), estimates are pooled across correct and incorrect responses, adjusted for accuracy and difficulty, and presented as model estimates ± standard error (s.e.); panels (b–e) come from linear mixed-effects models with participant-specific route and accuracy slopes. The main text and Supplementary Table 3 detail route differences in response-specific skin-conductance response (SCR) and heart-rate measures. Asterisks indicate route differences within each program, Holm-corrected across the four programs (*P*_Holm_): \**P*_Holm_ < 0.05; **P_Holm_ < 0.01; ***P_Holm_ < 0.001; ns, not significant. Yellow shading highlights statistically significant comparisons.

Accuracy was highest among psychology students (30.4%), intermediate among business and management (22.9%) and computer science students (16.8%), and lowest among foundation year students (2.1%; Fig. 7a). Academic program moderated the association between route and accuracy (*χ*^2^(3) = 20.4, *P* < 0.001; Fig. 7a), and a permutation test that reassigned programs across participants confirmed this interaction (2,000 permutations, *P* = 0.010)^61^. Among psychology students, insight was more accurate than analysis (45.0% versus 29.2%; OR 1.98, 95% CI 1.30– 3.01, *P*_Holm_ = 0.006). In contrast, among business and management students, insight was less accurate than analysis (17.1% versus 40.7%; OR 0.30, 95% CI 0.13–0.72, *P*_Holm_ = 0.020). For computer science and foundation year students, accuracy did not differ between insight and analysis (both *P*_Holm_ = 0.727), consistent with previous descriptive reports for this sample^18^. Only psychology students exhibited route differences in response time and arousal: their insight responses were approximately 17% faster (*P*_Holm_ < 0.001) and calmer (*P*_Holm_ = 0.017; Fig. 7b–e). Route interacted with program for these two measures (likelihood-ratio tests, *P* = 0.035 and 0.018), but not for confidence or valence (Supplementary Results). Program differences in accuracy remained after adjusting for age and sex (Supplementary Table 11). In no subset, excluding a single program, was insight more accurate than analysis, including the subset without foundation year students, whose accuracy was close to the floor (OR 0.99, *P* = 0.948; Supplementary Table 12). In the small group of business and management students (*n* = 9), the lower accuracy of insight persisted when each participant was excluded in turn (OR 0.19–0.36, all *P* ≤ 0.025). Eight of the nine participants were less accurate with insight than with analysis (Supplementary Table 12). Supplementary Results and Supplementary Fig. 6 provide error rates, omissions, and EDA and ECG changes by program.

## Discussion

Figure 8 summarizes the dissociation between insight experience and the accuracy of the accompanying solution.

**Fig. 8.**
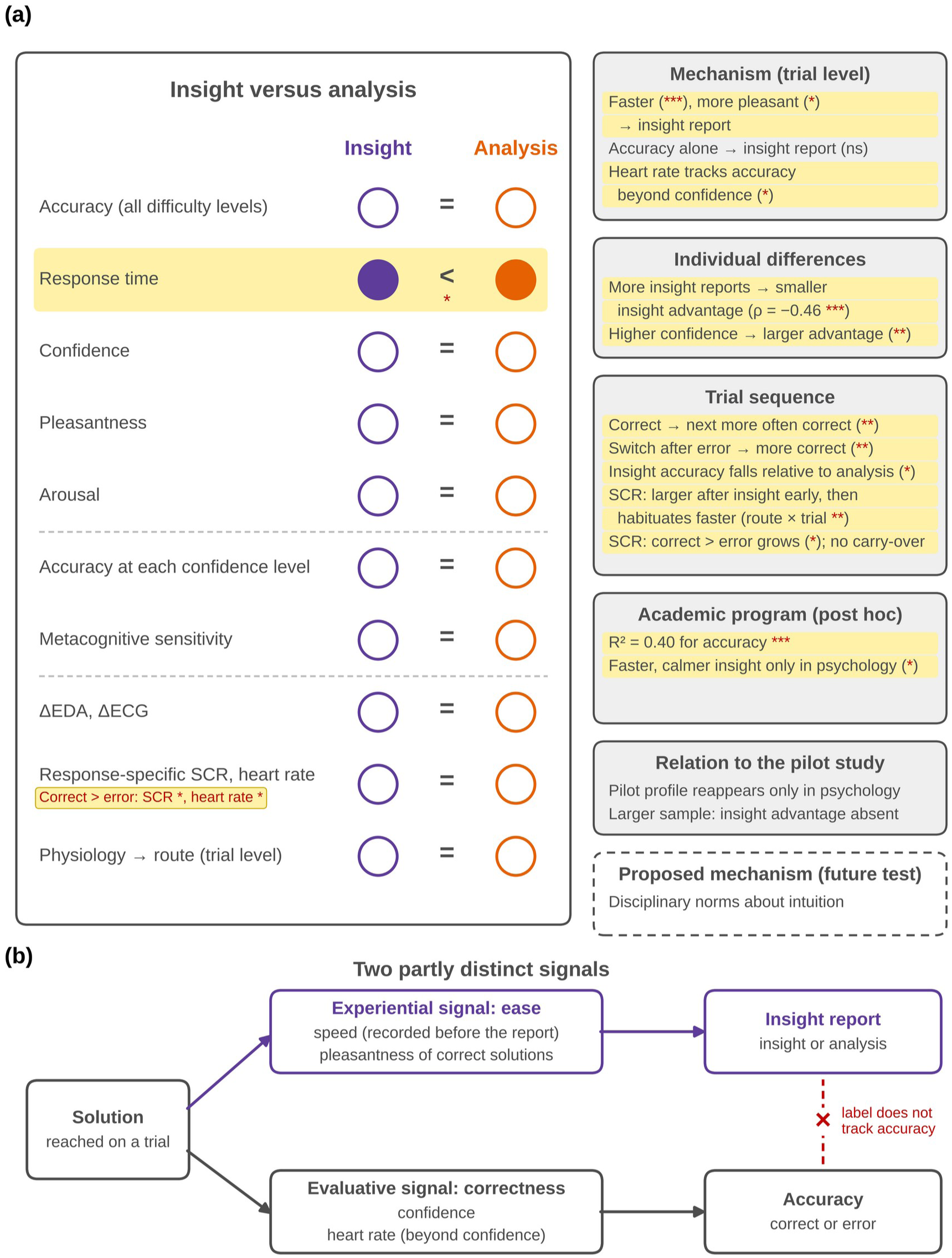
Summary of findings. (a) On the left, insight (purple) and analytic (orange) responses are compared. Filled circles indicate measures that differed for correct solutions, with the symbol between circles denoting the effect direction. Insight responses were faster than analytic responses (insight < analysis). Open circles with “=” indicate measures that did not differ, such as pleasantness and arousal after accounting for participant-specific route effects. Response-specific skin conductance responses (SCRs) and heart rate did not differ between routes but were larger following correct solutions than errors (Fig. 2j, k). On the right, the trial-level mechanism is summarized: faster and more pleasant solutions were more frequently reported as insight; accuracy alone did not predict the report, and heart rate tracked accuracy beyond confidence. Sources of variation in insight reliability included individual differences, trial sequence, academic program (post hoc), and the relation to the Italian pilot study. Within the trial sequence, SCRs after insight solutions were larger early in the task but habituated more rapidly, while the difference between correct responses and errors increased, and physiological effects did not persist into the next trial (Fig. 6c, d and Supplementary Results). Yellow shading indicates statistically significant results. The dashed box represents a proposed mechanism for future tests: disciplinary norms about whether intuitive feelings count as evidence. Red asterisks denote statistically significant effects: \**P* < 0.05; \*\**P* < 0.01; \*\*\**P* < 0.001. In the trial-sequence box, effects marked with a single asterisk did not survive false-discovery-rate correction. (b) Two partly distinct signals are identified. The ease of reaching a solution, as indicated by its speed prior to the report, and the pleasantness of correct solutions predicted whether it was reported as insight. Confidence and, beyond confidence, the heart-rate response after the solution tracked correctness. The insight report itself did not track accuracy.

The Aha! experience reflected the process of reaching a solution rather than its correctness. Insight and analytic solutions demonstrated comparable accuracy, with four out of five insight reports accompanying errors, similar to the proportion observed for analytic reports (78.1%; Fig. 2a). Correct insight solutions were completed more quickly than correct analytic solutions (Fig. 2b), while differences in pleasantness and calmness varied among participants and were not consistent across the sample (Figs. 2f, g and 5d). Confidence, rather than the solution route or its affective characteristics, distinguished correct from incorrect responses (Fig. 4). Peripheral physiological measures did not differentiate between routes but were sensitive to accuracy (Fig. 2j, k). The reliability of insight varied across individuals, academic programs, and, to a lesser degree, over the course of the task (Figs. 5–7). These findings may reflect two partly distinct signals (Fig. 8b)^6,59^. An experiential signal of ease predicted whether a solution was reported as insight (Supplementary Fig. 3). In contrast, an evaluative signal, conveyed by confidence and, to a lesser extent, by the cardiac response, tracked correctness.

These findings have implications for measuring insight. Insight research often treats a self-reported Aha! experience in CRA and similar tasks as a direct indicator of the solution process^4,8^. Yet the report is a metacognitive judgment about the solution^19^, can occur in problems that do not require restructuring^17^, and its association with correctness is context-dependent^15,20^. The present data introduce a moderator rarely examined in the existing literature. The relationship between insight and accuracy varied across academic disciplines and was primarily observed among psychology students, a group frequently sampled in insight research (Fig. 7)^19^. Rather than presuming the label reflects a distinct process, this study tested which property of the solution the label tracks. We examined the behavioral profile of insight, modeled its trial-level predictors, assessed its metacognitive value using type-2 signal detection^59^, and anchored physiological analyses on scored accuracy, which is independent of the label. This methodology distinguishes the experience of insight from the solution it accompanies.

### Insight signals ease of solution rather than accuracy

The absence of an accuracy advantage contrasts with previous CRA studies^8,9^ and is consistent with evidence for false insights^12,13^. Insight was marked by speed: correct insight solutions were faster than correct analytic ones, most strongly for easy and medium problems and at high confidence (Figs. 2b, 3b and 4b). Their affective profile varied between participants (Fig. 5d). This pattern reflects how easily a solution is reached, not its correctness. In this context, ease refers to how readily a solution came to mind on a given trial, not to the difficulty of the problem. The share of insight reports did not vary with normative problem difficulty (Fig. 3c). These findings support the view that the Aha! experience is a heuristic whose validity depends on context ^20^ and that correctness is a poor criterion for defining insight^15^. The Aha! experience is associated with reduced perceived problem difficulty^62^ and can arise when a solution comes faster than expected, a metacognitive prediction error^63^. Surprise at a solution reflects the discrepancy between expected and actual problem solvability^64^. Studies in which Aha! ratings tracked correct solutions used real-time or graded ratings and other tasks^16,19^; the report format may affect its diagnostic value. Likewise, surprise elicited by incongruent objects does not yield more original ideas^65^, which further separates the experience of an idea from its quality. The trial-level model makes this mechanism explicit: insight reports followed the speed of a solution among correct and incorrect responses alike, and the pleasantness of correct solutions, but not solution accuracy (Supplementary Fig. 3)^6^. The direction of these associations differs between cues. As we recorded response time before participants reported the route, we cannot attribute its association with insight to the label itself. Pleasantness was rated after the route report and may both influence and be influenced by the label. This fits the view that fluent processing produces positive affect, which is then read as a sign of solution quality^6,20^. The ease of reaching a solution may trigger the Aha! experience, and the label and its positive affect may then reinforce each other.

Arousal did not distinguish between solution routes once participant-specific route effects were considered (Fig. 2g), and only psychology students rated insight solutions as calmer (Fig. 7e). Relief is a recognized component of the Aha! experience^12^, and release from impasse tension^33^ may lower perceived arousal while reward-related circuits are active^40,41^. The present data indicate that this relief is not a general feature of insight reports but depends on the individual solver. Within a metacontrol framework, insight may signal the abrupt resolution of the tension between flexible search and persistent selection^21,25^, and the affective consequence of this resolution may vary with individual affect regulation. This interpretation aligns with the close relationship between affect, its regulation, and cognitive control^34,35,48,66^.

Low accuracy in this sample sharpens this conclusion. Accuracy was below the norms for easy and medium problems, and most responses were errors (Figs. 2a and 3a). In a free-response format, each typed candidate is a solution attempt, and the feeling of insight can attach to correct and incorrect candidates alike. In the present task, the feeling followed how easily a candidate came to mind, not whether it was correct. This pattern resembles stumpers, riddles that elicit plausible but incorrect answers^14^, and false insights more broadly^12,13^. Intuitive feelings are valid only when reliably linked to correct outcomes^20,67,68^. Low accuracy alone did not produce the dissociation: insight was not more accurate among the better-performing half of participants, whose accuracy matched the norms (Supplementary Table 8), and overall accuracy was unrelated to the insight advantage across participants (*ρ* = 0.16, *P* = 0.22). Confidence and peripheral responses tracked correctness within the same trials. The dissociation reflects how the feeling arises, not how often solvers succeed. When correct solutions are rare, ease becomes a less reliable indicator, precisely when solvers most need to decide whether to trust a sudden idea.

These findings align with models of adaptive decision-making that distinguish fast, intuitive processing from slow, deliberate processing, including in creative thinking^68^. In these models, fast judgments rest on heuristic cues whose validity depends on the structure of the environment^67,69^. Metacognitive reasoning theory identifies the relevant cue: the fluency with which an initial answer comes to mind produces a feeling of rightness that determines whether the solver deliberates further, independently of whether the answer is correct^70,71^. The Aha! experience showed this signature. Solution speed predicted the insight report for correct responses and errors alike. In contrast, confidence carried the accuracy information (Fig. 4 and Supplementary Fig. 3). On this view, the insight report functions as a fast, fluency-based judgment, and confidence as the slower evaluation that should govern whether a solution is accepted. This framework accounts for the context dependence of insight: a fluency-based cue is valid only where fluency and correctness covary^67,69^, as among psychology students, whose insight reports tracked accuracy (Fig. 7a). It characterizes the Aha! experience as an adaptive heuristic whose value depends on the match between the solver and the task, rather than as an inherently fallible signal.

### Confidence serves as a route-independent indicator of correctness

Confidence is a key dimension of the Aha! experience^5,12^. In this study, confidence did not differ between correct insight and correct analytic solutions, yet it predicted accuracy equally well for both solution routes (Fig. 4a, c and Supplementary Table 9). As confidence was rated after the answer had been typed, its association with accuracy was expected^59^. The informative result is that the route added nothing to it: at each confidence level, insight and analytic responses were equally accurate. Insight reports carried lower confidence only at a given speed (Supplementary Fig. 3), consistent with a label that follows ease rather than an evaluation of the answer^6^. Valence was informative only where it overlapped with confidence, and arousal and physiological measures added little. Confidence served as a route-independent metacognitive signal^59^, distinct from the affective component of insight^11,72^. This dissociation supports the distinction between the feeling of insight and the certainty that may accompany it^14,15^. People who rely on affect rather than confidence are likely to accept false insights as readily as correct ones^20^.

### The reliability of insight depends on the individual, the moment, and the discipline

Stable individual differences explained a large share of the variance in affect and accuracy but only 11% of the variance in insight reports (Supplementary Fig. 4). Each participant’s overall insight rate remained reliable (split-half reliability, 0.81). Insight reports depend more on the problem and the situation than on stable traits. Affective responses, in contrast, are more closely associated with stable individual characteristics^36,42^. Participants who reported insight most often benefited least from it (Fig. 5b), in all five robustness analyses, including a permutation null that rules out a statistical artifact of difference scores (Supplementary Table 10). A liberal criterion for labeling a solution as insight may lower its diagnostic value. From a metacontrol perspective, persistence-biased solvers may require more evidence before accepting a solution, whereas flexibility-biased solvers may accept solutions earlier^21,30^. Models of adaptive decision-making propose that individuals differ in how they balance fast, intuitive and slow, deliberate processing^68^. Participants with higher confidence benefited more from insight (Fig. 5c), suggesting that calibration, not the subjective experience itself, may underlie insight accuracy. Insight frequency was unrelated to overall accuracy, which is inconsistent with the assumption that better solvers report more insight. Insight accuracy declined relative to analytic accuracy as the task progressed (Fig. 6a), although this decline did not survive correction for multiple tests. Switching strategies after an error was followed by higher accuracy, although participants did not switch more often after errors (Fig. 6f). The decline is consistent with the view that the validity of the Aha! experience depends on context^20^. Higher accuracy after switching fits flexible control states, which enable solvers to abandon ineffective search strategies^21,30^. The classic insight profile, faster and calmer insight solutions, was observed only among psychology students (Fig. 7b, e). Groups may weigh the feeling of insight differently (see Disciplinary norms about intuition).

### Relation to the Italian pilot study

In the Italian pilot study, insight solutions were less frequent than analytic solutions and were more often correct, faster, and more pleasant^18^. In the present sample, insight was the most frequent response and was not more accurate, although its speed advantage persisted. The speed of insight generalized across language, laboratory, and population, whereas its pleasantness and association with accuracy appeared only among psychology students. Two analyses demonstrated that this association depends on both the sample composition and size. First, the pilot sample consisted of psychology undergraduates, and the pilot profile reappeared exclusively among psychology students (Fig. 7a–e). Bayes factors provided modest support for this contrast. The data indicated no advantage in the full sample (BF_01_ = 2.0–6.7 across priors), whereas among psychology students, the insight advantage received modest support (OR 1.91, 95% credible interval 1.06–3.30; BF_10_ = 2.0–3.7; Supplementary Table 5). Second, repeated sampling of pilot-sized groups of 15 participants (Supplementary Fig. 7) showed a significant insight advantage in 97% of psychology student samples, 3% of samples drawn from the full sample (close to the false-positive rate), and none of the samples drawn from the other programs. The pilot’s accuracy advantage was reproducible within its own population but did not generalize. Drawing a small sample from a single population can make a context-bound effect appear general^73^. Replications should first confirm that self-reported insight demonstrates the expected behavioral profile before examining physiological correlates^18^. In the present sample, route reports did not show this profile. We addressed this issue by anchoring the physiological analyses on accuracy, scored by comparison with the solution word, which is independent of how participants labeled their solutions.

### Peripheral physiological measures

Response-specific scoring of SCRs and beat-to-beat heart rate accounts for tonic drift and for habituation across trials^44,74^. It showed no peripheral signature of insight, whereas both measures were larger after correct solutions (Fig. 2j, k and Supplementary Table 2). Peripheral responses tracked solution accuracy, not the feeling of insight. Phasic SCRs scale with the novelty, intensity, and psychological significance of discrete events^43,44^, and a correct solution may be a more significant event than an error, whatever the route. The SCR effect overlapped with confidence, while the cardiac response to correct solutions persisted when confidence and speed were controlled (Results). Together with the trial-level model, these findings support the two partly distinct signals outlined above (Fig. 8b)^6,59^. The faster habituation of SCRs after insight solutions (Fig. 6c) fits this interpretation: a sudden solution is most novel early in the task, and responses to novel events decline with repetition^43,44^. In the same task, SCRs were larger after Aha than after non-Aha solutions^75^; in the present study, they differed by accuracy rather than by route. The planned change scores, averaged over the trial relative to a pre-trial baseline, did not distinguish the routes or correct responses from errors (Fig. 2h, i). This is expected for measures that are less sensitive to brief phasic responses (Supplementary Discussion)^43,76^. Neuroimaging meta-analyses locate insight within a distributed cortical network^77,78^; neural measures may capture a signature that peripheral responses miss.

### Disciplinary norms about intuition: a proposed mechanism

Academic program differences (Fig. 7) persisted after adjustment for age and sex (Supplementary Table 11), and all participants had native or native-like English (Methods). Vocabulary acquired through academic training may contribute^2,79,80^, as may motivation and creative experience^81–83^. We propose a further mechanism: disciplinary norms about whether feelings and sudden ideas count as evidence^84,85^. Phenomenal experience and control are distinct constructs^86^, formal training modifies reasoning in discipline-specific ways^87^, and metacontrol policies can be transmitted socially^22^. The contrasting associations between insight and accuracy in psychology students and in business and management students (Fig. 7a) fit this mechanism. Future studies can test it directly by measuring these norms together with intuitive and analytic thinking styles, which would separate the effects of training from self-selection into a discipline^88,89^.

### Implications for education, organizations and everyday life

Approaching the Aha! experience as a hypothesis to be tested, rather than as confirmation of a correct answer, offers practical benefits. In education, metacognitive training, assessed with type-2 indices, can strengthen reliance on confidence over affect^59^. Approaches that incorporate emotion and creativity into learning may further support such training^84,90^. In organizations, intuitive judgments work in familiar settings with prompt feedback but can mislead elsewhere^67^. Separating idea generation from evaluation and asking for explicit confidence ratings can reduce the risk of acting on false insights^20,91^. This matters because emotion influences how ideas are evaluated^92^. In daily life, sudden insights are a legitimate source of creativity^93,94^. Yet the feeling of insight can make statements appear true regardless of their validity^13^. Confidence, rather than the pleasantness of the experience, should guide decisions to act on such ideas (Fig. 4).

### Recommendations for insight research

We offer five recommendations that make self-reported insight more informative. First, accuracy should be reported by route together with the base rate of errors, as most insight reports can accompany errors when errors are common (Fig. 2a)^12^. Second, confidence should be measured alongside the insight report, as it carried the accuracy information that the label lacked (Fig. 4)^59^. Third, studies should report the academic background of their participants, as the link between insight and accuracy differed between disciplines (Fig. 7). Fourth, graded or real-time reports can capture the multidimensional Aha! experience better than a binary label^5,16,17^. Fifth, physiological or neural correlates of insight should be tested only once the reports show their expected behavioral profile (see Relation to the Italian pilot study).

### Opportunities for future research

The present findings open a new direction for insight research: the validity of the task itself. CRA problems were chosen because they yield many short insight and analytic solutions in the laboratory^7^. They are verbal, depend on lexical knowledge in the language of testing^2,80^, and are solved under time pressure. Even among native or native-like speakers, as in this study, a verbal task may reward the ease of lexical access, and the insight report may then index this ease rather than restructuring. Insight depends on how a problem is solved rather than on the problem type ^95^, and the present insight reports followed ease rather than accuracy. Whether a verbal association task captures insight in problem solving is an open question that future studies can address directly. Tasks that depend less on language, such as magic tricks^5^ or matchstick arithmetic problems^96^, can separate insight from lexical ease. New tasks can be developed through an iterative, design-based process. Design thinking frames a problem from the perspective of its users, generates several candidate solutions, and refines them through rapid prototypes and tests^97–99^. It treats early ideas as hypotheses to be tested, which reduces cognitive biases in innovation^100^. Applied to experimental design, researchers can prototype candidate tasks, test them in small groups for comprehension, solution rates, and the expected behavioral profile of insight reports, and refine them before a full study.

Further avenues follow from the present findings. A systematic review and meta-analysis of the accuracy effect could examine task, report format, time pressure, and population as moderators across studies. In everyday life, insights frequently emerge during prolonged engagement with personally meaningful problems, at work, at home, or during periods of incubation^101^, and they are shaped by interaction with materials and context^93,102^. Studies of real-world problem solving could test whether the feeling of insight is a more valid cue when individuals have sufficient time, receive feedback, and possess domain expertise^67^. Experience sampling in educational and workplace environments and tasks with manipulable materials are promising methods. Such research could assess disciplinary norms about intuition directly (Fig. 7), for instance by analyzing curricula and teachers’ statements, using discipline-neutral examples in instructions, and checking participants’ comprehension of the route definitions before the task^17,103^. Combining these approaches with assessments of metacontrol bias^30^ and with event-related physiological and electroencephalographic measures could clarify whether insight calibration occurs during idea generation or evaluation^104,105^. Manipulations of time pressure, combined with measures of whether solvers continue searching or verify a candidate answer, could test whether the Aha! experience acts as a fast, fluency-based signal that terminates the search for a solution^70,71^. These efforts would contribute to the collaborative research agenda proposed for creative cognition^106^.

### Validity of the route reports

Several observations show that participants used the route labels meaningfully. We repeated the familiarization trials until each participant understood the task (Methods). Correct insight solutions showed the expected speed advantage, faster solutions were more often labeled as insight, confidence distinguished correct responses from errors, each participant’s insight rate was reliable (split-half reliability, 0.81), and accuracy followed normative problem difficulty (Supplementary Discussion). The physiological accuracy effect is independent of the route reports. Whether students of different disciplines weigh the feeling of insight differently is a question for future studies (see Disciplinary norms about intuition).

### Limitations and risk mitigation

We identified seven risks and addressed each with a dedicated analysis or design choice. First, program effects emerged post hoc in groups of unequal size (9–22; Fig. 1b) without random assignment. We mitigated this risk with a permutation test, adjustment for age and sex, the exclusion of each program in turn, a leave-one-participant-out analysis of the smallest group, and Bayesian models (Supplementary Tables 5, 11 and 12); balanced samples from several institutions can extend these findings. Second, CRA problems are verbal and draw on lexical knowledge in the language of testing^2,80^. We mitigated this risk by including only students with native or native-like English (Methods). We cannot rule out that part of the dissociation reflects the verbal nature of the task itself, and we treat this as a direction for future research (Opportunities for future research). Third, quality control revealed two script issues: some triplets were repeated, and we reconstructed the difficulty labels. The main results held when we excluded the repeated triplets, replaced the labels with normative solution rates, or estimated difficulty from the data, and across 60 analytic specifications (Supplementary Table 7 and Supplementary Fig. 2). Fourth, type-2 AUROCs require correct responses and errors for each route, which restricted these analyses to 35–43 participants per route; a trial-level model of all 64 participants confirmed the results (Results). Fifth, the planned cardiac measure, the trial-wise mean ECG signal, is less sensitive to brief cardiac responses. We addressed this risk by deriving beat-to-beat heart rate from the raw ECG in an event-related analysis that follows published recommendations^44,74^. After data collection, we added physiological, sequential, and trial-position analyses to explain the divergence from the pilot study, controlled the false discovery rate across the time and sequence tests, and reported every analysis with its robustness checks (Methods and Supplementary Results). Sixth, a binary route report captures only part of the multidimensional Aha! experience^5,17^. Trial-wise ratings of confidence, valence, and arousal complemented the report, and graded reports and process-tracing methods can extend it^93,102^. Seventh, we inferred ease from solution speed and pleasantness. Speed was recorded before the report and is independent of it; trial-wise ratings of ease or perceived difficulty^62^ can test this account directly.

## Conclusion

The Aha! experience reflects the ease of reaching a solution rather than its accuracy (Fig. 8). On each trial, solution speed and, for correct solutions, pleasantness predicted whether a solution was labeled as insight, whereas confidence and, more weakly, the cardiac response tracked whether it was correct. Insight solutions were faster than analytic solutions but not more accurate, and four of five insight reports accompanied errors, a proportion similar to that of analytic reports. The classic insight profile appeared only among psychology students, the pilot study population, showing that the reliability of insight depends on the individual and the discipline. Within an adaptive decision-making framework, the Aha! experience functions as a fast, fluency-based signal whose validity depends on the context in which it arises. These findings call for validating the tasks used to study insight, particularly verbal association tasks, and treating the feeling of insight as a hypothesis to be tested. Training people to rely on their confidence when judging a sudden idea is a practical goal for education, organizations, and everyday decision-making.

## Methods

### Study context

We designed this independent study from the outset to replicate a pilot study conducted in Italy, which tested a small sample of 18 undergraduate psychology students (15 analyzed) with Italian materials and norms^80^. Given its small sample, the pilot study was not published separately; its main results, including the contrast between insight and trials without a response, are summarized in a preprint^18^. The present study adapted the pilot’s design, measures, and procedure but used English materials, a different laboratory and recording system, and a different student population. Its behavioral profile diverged from the pilot: insight reports were frequent, mostly accompanied errors, and showed lower confidence than analytic responses. The preprint reported the planned confirmatory test as non-diagnostic, addressed only the replication question, and did not analyze the physiological data^18^. Descriptive values differ slightly from those in the preprint, which included one participant code excluded from the present analysis (65 codes, 3,739 trials) and compared counts of correct responses between programs rather than trial-level accuracy.

This article analyzes the same sample at the trial level to explain why the pilot outcome was not reproduced. As planned, we extracted EDA and ECG change scores for each trial and linked them to the solution route, accuracy, and ratings for that trial. We then tested the pilot’s contrast of insight with trials without a response (Results and Supplementary Results). We derived heart rate, the most direct test of the pilot’s hypothesis, from the R peaks in the response-specific analysis (Physiological recording). After data collection, we conducted the remaining analyses to explain the divergence from the pilot and from earlier reports of an insight accuracy advantage. These include the trial-level model of the insight report and analyses of academic program, individual differences, and sequential effects.

### Participants

We recruited undergraduate students at Constructor University and recorded data from 65 participant codes. We conducted a priori power analysis in G*Power 3.1^107^ before data collection for the analysis of variance. It indicated that 42 participants would provide 0.95 power to detect an effect of f = 0.16 (η^2^_p_ = 0.029) at α = 0.05. As the final analyses used mixed models, the sensitivity analysis below gives the relevant power. We excluded one participant code owing to an entry error and noisy physiological data, leaving 64 participants (45 females and 19 males, as self-reported; mean age 19.9 ± 1.4 years, range 18–26; 61 right-handed). Participants were enrolled in psychology (*n* = 19), computer science (*n* = 22), business and management (*n* = 9), or the foundation year (*n* = 14). The foundation year is a one-year preparatory program for students who are still deciding on a discipline or strengthening their academic skills^108^. The proportion of women did not differ significantly between programs (computer science, 19 of 22; psychology, 13 of 19; foundation year, 8 of 14; business and management, 5 of 9; χ^2^(3) = 4.85, *P* = 0.18). We adjusted program effects for sex (Supplementary Table 11). A sensitivity analysis based on the precision of the main route comparison showed that this sample provided 80% power (two-sided α = 0.05) to detect an insight accuracy advantage of OR ≥ 1.62^109^. This is smaller than the advantage reported for CRA problems by Salvi et al.^9^, whose Experiment 1 found that 93.7% of insight responses and 78.3% of analytic responses were correct (OR ≈ 4.1).

CRA problems depend on lexical knowledge in the language of testing^2,80^. To ensure task comprehension, we screened each student’s nationality and language background with a questionnaire before enrollment and included only students with native or native-like English. Most participants were native English speakers; a few were bilingual speakers who had acquired English early in life through upbringing or family background (Supplementary Methods). No participant had previously taken part in insight research. We submitted the study protocol to the Ethics Committee of Constructor University (CU-EC; reference 2026-13). All participants gave written informed consent, and the study followed the Declaration of Helsinki.

### Materials

We selected 72 of the 144 English CRA problems with normative solution rates^2^, intending to present 24 easy, 24 medium, and 24 hard problems; the pilot study had used Italian problems and norms^80^. Each problem consisted of three cue words, each forming a compound word or phrase with a single solution word. After data collection, quality control identified two script issues, which we addressed (Data cleaning and protocol checks): five triplets appeared twice, and some triplets were placed in the wrong difficulty list. We removed most second presentations of repeated triplets during data cleaning and reconstructed each trial’s difficulty label from the English norms. The number of trials per level varied as a result (per participant: easy, mean 13.0, range 3–19; medium, 23.0, 11–29; hard, 20.4, 11–26). During data cleaning, we removed responses given within 3 s of problem onset (Data cleaning and protocol checks). The analyzed data set comprised 3,611 trials (833 easy, 1,471 medium, and 1,307 hard; 29–71 per participant, mean 56.4). Accuracy followed the normative order of difficulty (easy, 25.6%; medium, 16.7%; hard, 12.7%). It was close to the mean normative 15-s solution rate for hard problems (12.7% versus 15.1%) but lower for medium (16.7% versus 29.1%) and easy problems (25.6% versus 59.3%). Participants responded on 79.6– 86.7% of trials at each level.

### Procedure

Participants first received instructions about the task and about the difference between insight and analytic solutions (Fig. 1a). We told them that an insight solution comes to mind suddenly and unexpectedly, without the solver being able to say how it was found. An analytic solution, in contrast, is found by deliberately trying several words until the correct one is located, and the solver can report the steps that led to it^3,9^. After we attached the physiological sensors, participants completed familiarization trials, which we repeated until each participant understood the task. They then solved the problems in three blocks separated by two breaks (Fig. 1a). Each problem remained on screen for up to 15 s. When participants found a solution, they pressed Enter and typed their answer. They then indicated whether they had solved the problem by insight or by analysis and rated their confidence on a slider from 0 to 10 (recorded values, 1–9). Finally, they rated their affective state at the moment of the solution on the Self-Assessment Manikin^110^ for valence (1, extremely positive; 9, extremely negative) and arousal (1, extremely relaxed; 9, extremely aroused). Trials without a response within 15 seconds proceeded directly to the affective ratings, which referred to the end of the response window. Each participant completed the task in a single session of about 20 min, as described in the preprint^18^. E-Prime 3.0 (Psychology Software Tools, Pittsburgh, PA) presented the task, recorded responses and response times, and sent the event markers to the physiological recording.

### Physiological recording

We continuously recorded EDA, ECG, and frontalis and zygomaticus EMG at 2,000 Hz using a BIOPAC MP160 system (BIOPAC Systems, Goleta, CA). We synchronized task events with the recording hardware. E-Prime sent digital event markers from the stimulus computer’s parallel port through an STP100D isolated digital interface (BIOPAC Systems). These markers recorded the onset of each problem and each response in the AcqKnowledge recording, with the same timing as the recorded response times. This hardware synchronization, which the pilot study had not used, made manual alignment of the physiological signals with the task unnecessary. For the planned analysis, we extracted mean EDA (µS) and mean ECG in AcqKnowledge for two windows. The baseline window covered the 6 s before problem onset, and the trial window covered the 3 s before the response or the end of the response window. Change scores were the trial mean minus the baseline mean. EDA change scores were available for 2,929 responded trials from 63 participants, and ECG change scores for 2,824 responded trials from 61 participants.

Change scores of this kind compare signal levels at fixed time points and are sensitive to tonic drift and to responses elicited by task events^74^. In line with the publication recommendations for electrodermal measurement^74^, we scored the response to each task event in the raw recordings, trial by trial, in Python 3.13 with NeuroKit2 0.3.0^111^ and bioread 2025.05.02. We matched the digital event markers to 3,555 trials of 63 participants; for one psychology participant, neither the physiological recording nor the trial-level E-Prime log was available. We scored SCRs as the trough-to-peak amplitude 1–4 s after problem onset and after the response^44,74^, log-transformed, and scored for occurrence at minimum amplitudes of 0.01, 0.02, and 0.05 µS. We computed heart rate from artifact-corrected R–R intervals of the raw ECG. Heart-rate change was the mean heart rate 0–4 s after each event minus the mean in the preceding second; we excluded six participants with fewer than 70% valid beats from this measure. EMG was band-pass filtered (20–450 Hz), expressed as root-mean-square amplitude, and scored as the change 0–2 s after the response relative to the preceding second, standardized within participants. Linear mixed-effects models with random intercepts and random route and accuracy slopes for participants tested route, accuracy, and trial number, capturing habituation over the task^44^; we tested response occurrence with logistic GEE (Supplementary Methods).

### Data cleaning and protocol checks

We addressed two script issues that the preprint does not describe^18^: repeated triplets and triplets placed in the wrong difficulty list. We tested the influence of each issue using trial-level E-Prime output, which records the cue words for every trial and was available for 63 of the 64 participants. Excluding the 16 remaining second presentations of repeated triplets did not change the results (Supplementary Table 7). We replaced the reconstructed difficulty labels with each triplet’s normative 15-s solution rate, which avoids categorizing a continuous measure^112^. Alternatively, we assigned each triplet its most frequent label or labels defined by tertiles of the normative rates (cut-offs, 20.7% and 35%). Finally, we estimated each triplet’s difficulty from the data with mixed logistic models with crossed random intercepts for participants and triplets^60,113^. We fitted these models with and without the normative rate as a covariate and with route slopes varying across participants and triplets^56^. The reconstructed labels did not follow a single cut-off of the normative rates; 55 trials (1.5%) carried a label different from the one the same triplet received for most participants. Odds ratios from the crossed models are conditional on participant and triplet and not on the scale of the equivalence bounds, which refer to the GEE estimate. To test for practice effects, we excluded each participant’s first 4 or 12 trials (Results; Supplementary Table 7).

We removed responses given within 3 s of problem onset (660 trials) during data cleaning; this criterion separates SCRs to the solution from those evoked by problem onset^74^. Fast responses were frequently correct (64.1%) and mostly reported as insight (67.4%). We repeated all behavioral analyses and the trial-level model of the insight report with these trials included, as a separate sensitivity analysis using the same model specifications (Sensitivity analysis 1; Supplementary Information). We scored each typed answer by comparison with the solution word, and we drew ratings from the trial-level E-Prime output. Physiological responses were not analyzed for these trials because their response window overlaps the response to problem onset. A specification curve analysis^57,58^ combined four factors: five ways of handling difficulty, inclusion or exclusion of responses faster than 3 s, exclusion of none, the first 4, or the first 12 trials, and adjustment or no adjustment for program. This yielded 60 specifications (Supplementary Fig. 2).

Across all 63 recordings, the hardware markers matched the E-Prime trials one-to-one, including the familiarization trials, and each marker had the expected type (response or no response). Marker latencies agreed with the response times recorded by E-Prime within 51 ms (median 23 ms). To guarantee exact alignment, we identified each trial’s event by its position in the E-Prime log rather than by time alone. This position-based extraction corrected 21 trials (0.6%) that a time-based extraction had linked to a neighboring event, and all physiological results reported in this article are based on it.

### Statistical analysis

Analyses included 3,611 trials from 64 participants. The initial database comprised 3,739 trials across 65 participant codes; we removed the 128 trials from the excluded code and corrected an identifier error affecting two participants before analysis. We classified trials as correct responses, errors, or omissions. We analyzed accuracy with logistic GEE with an exchangeable working correlation and participant clusters^114^, using solution route, difficulty (reference, easy), and academic program (reference, psychology) as predictors. We analyzed response time (log-transformed), confidence, valence, and arousal with linear mixed-effects models fitted by restricted maximum likelihood, with solution route, accuracy, their interaction, difficulty, and program as fixed effects. Random effects comprised participant intercepts and uncorrelated participant slopes for route, accuracy, and their interaction; slope terms whose variance was estimated as zero were removed^56,115^. We used the same structure, with slopes for all within-participant predictors of interest, for every linear mixed-effects model in which route was a predictor.

We estimated simple effects of route as contrasts of model-estimated means for correct responses and errors, with Satterthwaite degrees of freedom^116^, and Holm-corrected across the four outcomes^117^. Because the participant-level variance of EDA and ECG change was estimated as zero, we analyzed these scores with ordinary least-squares regression with participant-clustered standard errors, and we Holm-corrected the accuracy effects across the two signals. We adjusted model-estimated means to the average difficulty and program distribution. We tested equivalence of insight and analytic accuracy with two one-sided tests^118^ using odds-ratio bounds of 0.60 and 1.68, which correspond to a small effect^119^. Bayes factors for the route effect on accuracy came from full Bayesian mixed logistic models with crossed random intercepts for participants and triplets and participant-specific route slopes. We used three normal priors for the route effect (s.d. 0.5, 1 and 2 on the log-odds scale) and computed Bayes factors with the Savage–Dickey density ratio (Supplementary Methods)^120,121^. Supplementary Table 5 includes approximations from the Bayesian information criterion^122^. All tests were two-sided with α = 0.05. Within each family of related tests (outcomes, physiological signals, difficulty levels, confidence levels, programs, and correlations), P values were Holm-corrected, as indicated by *P*_Holm_. We corrected time and sequence tests for the false discovery rate (Results). Each remaining analysis addressed a single question and was tested once at α = 0.05. Error bars show model-based or participant-clustered s.e. for trial-level estimates and the s.e.m. for participant means. We conducted analyses in Python 3.13 with statsmodels 0.15^123^. We fitted linear mixed-effects models and models with crossed random effects in R 4.3.3 with lme4 1.1-35 and lmerTest^116,124^, and Bayesian models with brms 2.20.4 and Stan^120,125^.

### Trial-level model of the insight report

To identify what predicts an insight report, we modeled the reported route for each trial as a function of speed (negative log response time), confidence, valence (reversed: higher values denote more pleasant states), arousal, and accuracy. We standardized cues within participants. The mixed logistic model included crossed random intercepts for participants and triplets and uncorrelated participant slopes for each cue and for accuracy; components whose variance was estimated as zero were removed^56,60^. We refitted the model separately for errors and correct responses. We refitted the physiological accuracy models with crossed random effects, with confidence and speed as covariates, and with the length of the typed answer (characters, standardized within participants) as a measure of typing. P values for these linear mixed models are Wald tests.

### Academic program

We examined program effects post hoc. We tested effects on accuracy, insight reports, errors, and omissions with Wald χ^2^ tests, and estimated the variance in accuracy explained by program from participant-level means (R^2^). We Holm-corrected pairwise comparisons and tested route effects within each program. We tested route × program interactions for response time and ratings with likelihood-ratio tests in models with participant route and accuracy slopes. We tested the route × program interaction on accuracy with a permutation test that reassigned programs across participants (2,000 permutations)^61^. We tested robustness to age and sex by adding both as covariates and repeated the key analyses after excluding each program in turn (Supplementary Table 12).

### Metacognition

We quantified metacognitive sensitivity for each participant and route as the type-2 AUROC ^59,126^. Type-2 receiver operating characteristic analysis derives from signal detection theory, is non-parametric, and is independent of response bias. It estimates how well a cue separates correct responses from errors. Model-based indices such as meta-*d*′ require a two-alternative type-1 decision with known stimulus classes, which free-response CRA problems do not provide. Type-2 AUROC is the appropriate signal-detection index for free-response tasks and the recommended non-parametric measure when model-based estimates cannot be fitted^59,127^. Type-2 sensitivity depends on type-1 performance^59,128^. Comparisons between routes are interpretable only if the routes do not differ in accuracy, a condition met in the present data (20.1% versus 21.9%; OR 0.97, *P* = 0.872). We computed AUROCs for confidence, response time (faster responses treated as correct), valence and arousal (lower ratings treated as correct), and EDA and ECG change (larger changes treated as correct). We computed them for participants with at least two correct responses and two errors per route. We compared AUROCs with 0.5 using one-sample *t*-tests and between routes using paired *t*-tests, and we confirmed these results with Wilcoxon tests. We further modeled accuracy as a function of confidence level (low, 1–3; medium, 4–6; high, 7–9), route, and their interaction. A trial-level GEE tested confidence, valence, arousal, and response time as joint predictors of accuracy. As the AUROC criterion excluded participants with too few correct responses or errors, we tested whether any cue predicted accuracy differently for insight and analytic responses in all 64 participants. This trial-level GEE used cues standardized within participants and adjusted for difficulty and program. No cue showed such a difference (route × cue interactions: confidence, OR 1.05, *P* = 0.751; response time, OR 0.98, *P* = 0.853; valence, OR 1.19, *P* = 0.224; arousal, OR 1.19, *P* = 0.102; EDA change, OR 0.94, *P* = 0.490; ECG change, OR 0.99, *P*= 0.915).

### Individual differences

We estimated intraclass correlations from intercept-only mixed models; for binary outcomes, we computed the latent-scale intraclass correlation, fixing residual variance at π²/3^129^. We correlated participant-level measures with Spearman’s *ρ*. We computed partial correlations controlling for program and corrected *P values* with the Benjamini–Hochberg procedure (*q*). We tested between-participant variability in route effects by adding random slopes and comparing models with likelihood-ratio tests. We assessed robustness in five ways. First, we computed bootstrap confidence intervals for the correlations (5,000 participant resamples). Second, trial-level GEE tested cross-level interactions between route and participant-level insight frequency or mean confidence, which avoids difference scores. Third, a mixed logistic model included participant-specific route slopes. Fourth, we computed split-half reliability from odd and even trials with the Spearman–Brown correction. Fifth, we performed a permutation null by shuffling route labels within each participant (10,000 permutations).

### Trial position and sequential effects

Trial position was the order of trials within each participant’s task. We tested time-on-task effects by adding standardized trial position and its interaction with route to the models of accuracy, responding, insight reports, response time, ratings, and physiology. We then re-estimated the main results with trial position as a covariate. For the pilot study’s trial-level contrast, we standardized EDA and ECG change scores within participants. Logistic GEE, adjusted for difficulty and trial position, tested whether these scores predicted insight relative to unanswered trials, insight relative to analytic responses, and the presence of a response. We tested sequential effects with logistic GEE predicting accuracy on trial n from the outcome of trial n − 1. We adjusted these models for difficulty, trial position, and each participant’s accuracy on all other trials, which separates trial-to-trial dependencies from stable differences between participants^130^. Further models tested the outcome of trial n − 2, route persistence, the rate of route switching after errors and after correct responses^131^, and the interaction between the previous outcome and route continuity. As these time and sequence analyses were added after data collection, we controlled the false discovery rate across the 18 tests reported for them^132^.

### Pilot-sized samples

To test whether a pilot-sized sample could produce the pilot’s insight accuracy advantage, we drew 1,000 random sets of 15 participants (without replacement) from the full sample, from the psychology students only, and from the other programs. For each set, a logistic GEE of accuracy on route, adjusted for difficulty, gave the odds ratio for insight versus analysis and its P value. Sets drawn from the 19 psychology students share most of their members; they indicate the consistency of the effect in this population, not independent replications (Supplementary Fig. 7).

## Supplementary analyses

We estimated route effects on accuracy, response time, and ratings separately for each difficulty level and Holm-corrected them across levels (Supplementary Table 4). The Supplementary Information compares the random-slope estimates with those of random-intercept models (Supplementary Table 1). It reports intraclass correlations and random slopes, program effects on physiology for correct responses and errors, habituation and carry-over of physiological responses, Bayes factors by program, and pilot-sized samples (Supplementary Results and Supplementary Methods).

## Data availability

De-identified trial-level behavioral and physiological data have been provided to the journal for peer review and will be made publicly available upon publication of the peer-reviewed article. They include every presented trial, the reason for any exclusion, participant characteristics, the list of problems with their normative solution rates, and the dataset for Sensitivity analysis 1. Raw E-Prime logs and BIOPAC recordings are available from the corresponding author on request.

## Code availability

We provided the Python and R scripts used for all analyses, figures, physiological extraction, and robustness checks to the journal for peer review, and we will make them publicly available upon publication of the peer-reviewed article.

## Acknowledgements

We adapted the experimental design and E-Prime script from the pilot study conducted in Italy. We thank the researchers at the University of Padova for conducting the pilot study and the researchers at the University of Trieste for valuable exchanges of ideas and comments. This research received no specific funding.

## Author contributions

Conceptualization: R.K., A.K. and B.H. Investigation (data collection): S.T. and R.K. Data curation (physiological preprocessing): S.T. and R.K. Supervision: R.K. and A.K. Resources: A.K. Formal analysis: R.K., B.H. and A.K. Visualization: R.K. Writing – original draft: R.K. Writing – review and editing: R.K., B.H. and A.K. All authors approved the final manuscript.

## Supplementary information

Supplementary Results (including Sensitivity analysis 1), Supplementary Discussion, Supplementary Methods, Supplementary Figs. 1–7, Supplementary Tables 1–12 and Supplementary References are provided in a separate Supplementary Information file.

