## Supplementary Information for "The Aha! experience signals ease, not accuracy"


Data and code: the de-identified trial-level data (Supplementary Data 1) and the analysis scripts (Supplementary Software 1) have been provided to the journal for peer review and will be made publicly available upon publication of the peer-reviewed article.

#### Contents


Supplementary Results

Supplementary Discussion

Supplementary Methods

Supplementary Fig. 1 | Sensitivity analysis 1: summary of findings with all responses, including those faster than 3 s

Supplementary Fig. 2 | Specification curve analysis of the accuracy comparison between insight and analytic responses

Supplementary Fig. 3 | Trial-level model of the insight report

Supplementary Fig. 4 | Stable individual differences and participant-specific route effects

Supplementary Fig. 5 | Habituation of physiological responses at problem onset

Supplementary Fig. 6 | Program effects on physiology for correct responses and errors

Supplementary Fig. 7 | Insight accuracy advantage in pilot-sized samples

Supplementary Table 1 | Effects of solution route (insight minus analysis) on response time, confidence and affect

Supplementary Table 2 | Response-specific physiological analysis

Supplementary Table 3 | Response-specific physiology by academic program

Supplementary Table 4 | Route effects at each difficulty level (statistics for Fig. 3)

Supplementary Table 5 | Bayes factors for the route effect on accuracy: (a) full Bayesian models; (b) BIC approximation

Supplementary Table 6 | Sensitivity analysis 1: main analysis versus all responses

Supplementary Table 7 | Robustness to script issues

Supplementary Table 8 | Characteristics of better- and lower-performing participants

Supplementary Table 9 | Type-2 AUROC for all cues

Supplementary Table 10 | Robustness of the individual-difference findings (statistics for Fig. 5e, f)

Supplementary Table 11 | Program differences adjusted for age and sex

Supplementary Table 12 | Key results after excluding each academic program, and checks of the business and management result

Supplementary References

### Supplementary Results

This section gives the full statistics for results summarized in the main text.

#### Speed and affect of insight and analytic responses

Supplementary Table 1 reports the route effects on response time, confidence, valence, and arousal from the linear mixed-effects models with participant-specific random slopes and compares them with models that included random intercepts only.

**Supplementary Table 1 | Effects of solution route (insight minus analysis) on response time, confidence and affect**

| Outcome | Correct solutions: $b$ [95% CI] | $P_{Holm}$ | Errors: $b$ [95% CI] | $P_{Holm}$ | Interaction: $b$ [95% CI] | $P$ ($P_{Holm}$) | Random intercepts only: correct, $b$ ($P_{Holm}$) |
| --- | --- | --- | --- | --- | --- | --- | --- |
| Response time (log ms) | −0.11 [−0.19, −0.03] | 0.025 | −0.06 [−0.12, −0.01] | 0.089 | −0.05 [−0.12, 0.03] | 0.231 (0.924) | −0.17 (<0.001) |
| Confidence (1–9) | −0.22 [−0.71, 0.28] | 0.976 | −0.20 [−0.63, 0.22] | 0.574 | −0.01 [−0.38, 0.36] | 0.946 (1.000) | 0.21 (0.085) |
| Valence (1–9) | −0.16 [−0.50, 0.17] | 0.976 | −0.18 [−0.45, 0.09] | 0.574 | 0.01 [−0.25, 0.27] | 0.915 (1.000) | −0.45 (<0.001) |
| Arousal (1–9) | −0.05 [−0.35, 0.24] | 0.976 | −0.13 [−0.36, 0.11] | 0.574 | 0.08 [−0.18, 0.33] | 0.560 (1.000) | −0.28 (0.008) |

Estimates are unstandardized coefficients from linear mixed-effects models with route, accuracy, their interaction, difficulty, and academic program (post hoc covariate) as fixed effects, random participant intercepts, and uncorrelated participant slopes for route, accuracy, and their interaction (zero-variance components removed; for arousal, the interaction slope). Simple effects are contrasts of model-estimated means for correct responses (624 trials) and errors (2,357 trials), with Satterthwaite degrees of freedom; the interaction tests whether the insight effect differs between correct responses and errors. The last column gives the effect for correct solutions from the earlier models with a random intercept only. We applied Holm correction across the four outcomes. Lower valence values denote more pleasant states; higher arousal values denote higher arousal. Abbreviations: $b$, unstandardized coefficient; CI, confidence interval; ms, milliseconds; $P_{Holm}$, Holm-corrected $P$ value.

#### Response-specific physiology

A response-specific re-analysis of the raw recordings confirmed the planned analyses (Fig. 2j, k and Supplementary Table 2). All models included participant-specific route and accuracy slopes. Skin-conductance responses (SCRs) after problem onset and after the solution habituated over the course of the task ($P = 0.004$ and $P < 0.001$) but did not differ between insight and analytic responses (onset, $b = 0.01$, 95% confidence interval (CI) −0.06 to 0.07, $P = 0.878$; solution, $b = -0.04$, 95% CI −0.11 to 0.04, $P = 0.330$; log units). In contrast, SCRs after the solution were larger for correct responses than for errors ($b = 0.13$, 95% CI 0.01 to 0.26, $P = 0.042$). Heart rate showed the same pattern ($b = 0.61$ beats per minute, 95% CI 0.11 to 1.11, $P = 0.016$; 57 participants). Both accuracy effects remained after Holm correction across the two signals ($P_{Holm} = 0.042$ and 0.033) and when triplets were modeled as crossed random effects (SCR, $b = 0.13$, $P = 0.044$; heart rate, $b = 0.61$ beats per minute, $P = 0.017$). Adjusting for confidence removed the SCR effect ($b = 0.11$, 95% CI −0.02 to 0.24, $P = 0.115$) but not the heart-rate effect ($b = 0.66$, $P = 0.018$). The heart-rate effect persisted when we added response speed ($b = 0.71$ beats per minute, 95% CI 0.16 to 1.26, $P = 0.011$). With random intercepts only, the accuracy effects were $b = 0.12$ ($P = 0.009$) for the SCR and $b = 0.63$ ($P = 0.013$) for heart rate.

#### Supplementary Table 2 | Response-specific physiological analysis

| Measure | Trials (participants) | Insight minus analysis<br>$b$ or OR ($P$) | Correct minus error<br>$b$ or OR ($P$) | Trial number<br>$b$ or OR ($P$) |
|---|---|---|---|---|
| SCR amplitude after problem onset (log) | 2,931 (63) | 0.01 (0.878) | −0.05 (0.280) | −0.003 (0.004) |
| SCR occurrence after problem onset, ≥0.01 µS | 2,931 (63) | 0.97 (0.644) | 0.92 (0.369) | 0.993 (0.003) |
| SCR occurrence after problem onset, ≥0.02 µS | 2,931 (63) | 0.93 (0.299) | 0.92 (0.372) | 0.993 (0.002) |
| SCR occurrence after problem onset, ≥0.05 µS | 2,931 (63) | 0.95 (0.465) | 0.90 (0.267) | 0.993 (0.021) |
| SCR amplitude after the solution (log) | 2,931 (63) | −0.04 (0.330) | 0.13 (0.042) | −0.008 (<0.001) |
| SCR occurrence after the solution, ≥0.01 µS | 2,931 (63) | 0.92 (0.241) | 1.22 (0.042) | 0.989 (<0.001) |
| SCR occurrence after the solution, ≥0.02 µS | 2,931 (63) | 0.93 (0.365) | 1.25 (0.024) | 0.989 (<0.001) |
| SCR occurrence after the solution, ≥0.05 µS | 2,931 (63) | 0.96 (0.605) | 1.21 (0.045) | 0.989 (<0.001) |
| SCR amplitude after the solution, correct responses only (log) | 597 (59) | 0.00 (0.982) | — | −0.002 (0.214) |
| Heart-rate response after problem onset (beats per minute) | 2,688 (57) | −0.19 (0.356) | −0.17 (0.535) | −0.017 (0.003) |
| Heart-rate response after the solution (beats per minute) | 2,688 (57) | −0.07 (0.751) | 0.61 (0.016) | −0.007 (0.205) |
| Frontalis EMG response after the solution (z) | 2,931 (63) | 0.03 (0.420) | 0.07 (0.104) | −0.002 (0.140) |
| Zygomaticus EMG response after the solution (z) | 2,523 (53) | −0.04 (0.255) | 0.08 (0.121) | 0.000 (0.988) |

Analysis of responded trials. Amplitudes and heart-rate and EMG responses: linear mixed-effects models with route, accuracy and trial number as fixed effects, random participant intercepts, and participant-specific route and accuracy slopes (zero-variance components removed); $b$ is the unstandardized coefficient. Occurrence: logistic GEE (exchangeable correlation, clustered by participant); values are odds ratios (OR), and the trial-number OR is per trial. SCR amplitude: maximum 1–4 s after the event minus the minimum in the first second[1], analyzed as $\ln(1 + 10 \times \text{amplitude in µS})$. Heart-rate response: mean heart rate derived from the ECG 0–4 s after the event minus the preceding 1 s; six participants with fewer than 70% valid beats were excluded. EMG response: root mean square 0–2 s after the event minus the preceding 1 s, z-scored within participants. Across all 3,555 trials, including those without a response, the SCR after problem onset habituated ($b = -0.003$, $P < 0.001$). Abbreviations: GEE, generalized estimating equations; OR, odds ratio; SCR, skin-conductance response; ECG, electrocardiogram; EMG, electromyography; µS, microsiemens; s, seconds.

SCRs of at least 0.01 microsiemens (µS) followed 41% of problem onsets and 46% of solutions, and both habituated over the course of the task (Supplementary Table 2). Neither SCR amplitude nor SCR occurrence differed between insight and analytic responses, after problem onset or after the solution, at any amplitude criterion. Route did not affect the SCR among correct responses alone ($b = 0.00$, $P = 0.995$; 597 trials, 59 participants). SCRs after the solution were larger and more frequent for correct responses than for errors at every criterion (odds ratios 1.21–1.25, all $P \leq 0.045$). Heart rate after the solution did not differ by route ($P = 0.683$). The heart-rate response after problem onset diminished over the course of the task ($P = 0.003$). Frontalis and zygomaticus responses did not differ by route ($P = 0.420$ and $P = 0.255$) or by accuracy ($P = 0.103$ and $P = 0.120$).

Within each academic program, neither SCR nor heart rate after the solution differed between insight and analytic responses (all $P_{\text{Holm}} \geq 0.42$; Supplementary Table 3). Program did not moderate the route effects (SCR, $\chi^2(3) = 4.22$, $P = 0.238$; heart rate, $\chi^2(3) = 3.08$, $P = 0.380$) or the accuracy effects (SCR, $\chi^2(3) = 2.99$, $P = 0.393$; heart rate, $\chi^2(3) = 4.50$, $P = 0.213$). The accuracy effect for heart rate in psychology students ($P = 0.016$) did not survive Holm correction ($P_{\text{Holm}} = 0.064$).

**Supplementary Table 3 | Response-specific physiology by academic program**

| Program | SCR: trials (participants) | SCR: insight minus analysis<br>$b$ ($P_{\text{Holm}}$) | SCR: correct minus error<br>$b$ ($P$; $P_{\text{Holm}}$) | Heart rate: trials (participants) | Heart rate: insight minus analysis<br>$b$ ($P_{\text{Holm}}$) | Heart rate: correct minus error<br>$b$ ($P$; $P_{\text{Holm}}$) |
|---|---|---|---|---|---|---|
| Psychology | 782 (18) | −0.02 (1.000) | 0.12 (0.072; 0.288) | 755 (17) | −0.10 (1.000) | 1.03 (0.016; 0.064) |
| Computer science | 1,001 (22) | −0.04 (1.000) | 0.07 (0.361; 0.722) | 916 (20) | 0.28 (1.000) | 0.29 (0.530; 1.000) |
| Business and management | 442 (9) | 0.13 (1.000) | 0.39 (0.156; 0.468) | 344 (7) | −0.79 (0.904) | −0.30 (0.598; 1.000) |
| Foundation year | 706 (14) | −0.12 (0.424) | 0.07 (0.784; 0.784) | 673 (13) | −0.27 (1.000) | 1.47 (0.404; 1.000) |
| Route × program, $\chi^2(3)$ ($P$) | | 4.22 (0.238) | | | 3.08 (0.380) | |
| Accuracy × program, $\chi^2(3)$ ($P$) | | | 2.99 (0.393) | | | 4.50 (0.213) |

Linear mixed-effects models of responded trials within each program, with route, accuracy and trial number as fixed effects, random participant intercepts, and participant-specific route and accuracy slopes (zero-variance components removed). SCR amplitude after the solution was analyzed as ln(1 + 10 × amplitude in µS); heart-rate change after the solution in beats per minute, excluding participants with fewer than 70% valid beats. $P_{\text{Holm}}$ values are corrected across the four programs. Interactions were tested with likelihood-ratio tests in models of all participants that added route × program or accuracy × program terms. Abbreviations: $b$, unstandardized coefficient; SCR, skin-conductance response; $P_{\text{Holm}}$, Holm-corrected $P$ value.

The event-related measures agree with the planned analyses. No physiological response distinguished insight from analysis, in the full sample or within any academic program, whereas the responses after the solution tracked accuracy.

#### Difficulty levels

Supplementary Table 4 reports the route effects on accuracy, response time, and ratings at each difficulty level (Fig. 3).

**Supplementary Table 4 | Route effects at each difficulty level (statistics for Fig. 3)**

| Level | Responses (n) | Insight (%) | Correct: insight versus analysis (%)<br>OR [95% CI], $P_{\text{Holm}}$ | Response time (log ms)<br>b, $P_{\text{Holm}}$ | Confidence<br>b, $P_{\text{Holm}}$ | Valence<br>b, $P_{\text{Holm}}$ | Arousal<br>b, $P_{\text{Holm}}$ |
|---|---|---|---|---|---|---|---|
| Easy | 722 | 54.8 | 30.3 versus 28.5<br>1.04 [0.69, 1.58], 1.000 | −0.17, 0.015 | 0.10, 1.000 | −0.31, 0.218 | −0.01, 1.000 |
| Medium | 1218 | 55.2 | 19.6 versus 20.7<br>1.09 [0.77, 1.54], 1.000 | −0.14, 0.026 | 0.01, 1.000 | −0.43, 0.218 | −0.19, 1.000 |
| Hard | 1041 | 52.8 | 13.5 versus 18.7<br>0.75 [0.46, 1.24], 0.796 | −0.12, 0.072 | 0.18, 1.000 | −0.43, 0.218 | −0.03, 1.000 |

Accuracy was modeled with logistic GEE adjusted for program; response time and ratings were modeled for correct responses (easy, 213; medium, 245; hard, 166 trials) with linear mixed-effects models including route × difficulty and program, with participant-specific route slopes. b is the insight minus analysis difference (negative valence values denote more pleasant ratings; negative arousal values denote calmer ratings). Route × difficulty interaction for accuracy: Wald $\chi^2(2) = 3.90$, $P = 0.142$. Abbreviations: GEE, generalized estimating equations; OR, odds ratio; CI, confidence interval; b, unstandardized coefficient; ms, milliseconds; $P_{\text{Holm}}$, Holm-corrected $P$ value.

#### Bayes factors for the route effect on accuracy

In the full sample, full Bayesian models favored the absence of a route effect on accuracy under each prior (odds ratio (OR) 0.85, 95% credible interval 0.56–1.28; Bayes factor in favor of no effect ($BF_{01}$) = 2.0, 3.7, and 6.7 for the narrow, medium, and wide priors; Supplementary Table 5). The posterior probability that insight was more accurate than analysis was 0.21. Among psychology students, the models modestly supported an insight advantage, as in the pilot study (OR 1.91, 95% credible interval 1.06–3.30; Bayes factor in favor of an effect ($BF_{10}$) = 3.7, 2.9, and 2.0). Across the other programs, insight was less accurate than analysis (OR 0.54, 0.33–0.91; BF10 = 5.3, 3.7 and 2.6), mainly for business and management students (OR 0.30, 0.10–1.00; $BF_{10}$ = 5.0). For computer science and foundation year students, the data weakly favored no route effect ($BF_{01}$ = 1.9 and 2.0). The approximation from the Bayesian information criterion (BIC) gave similar estimates. As it implies a wide prior, it yielded larger Bayes factors for the absence of an effect (full sample, $BF_{01}$ = 21 with random slopes and 37 with random intercepts; psychology, $BF_{10}$ = 0.50 with random slopes and 58 with random intercepts). The null result in the full sample combines an insight advantage among psychology students with no advantage or an analytic advantage in the other programs.

Supplementary Table 5 | Bayes factors for the route effect on accuracy: (a) full Bayesian models; (b) BIC approximation

##### (a) Full Bayesian models

| Sample | $n$ | Trials | OR (95% CrI) | P(I > A) | $BF_{10}$ (s.d. 0.5) | $BF_{10}$ (s.d. 1) | $BF_{10}$ (s.d. 2) |
| --- | --- | --- | --- | --- | --- | --- | --- |
| Full sample | 64 | 2,981 | 0.85 (0.56–1.28) | 0.210 | 0.49 | 0.27 | 0.15 |
| Psychology | 19 | 832 | 1.91 (1.06–3.30) | 0.983 | 3.70 | 2.91 | 2.02 |
| Computer science | 22 | 1,001 | 0.74 (0.40–1.36) | 0.146 | – | 0.52 | – |
| Business and management | 9 | 442 | 0.30 (0.10–1.00) | 0.025 | – | 5.03 | – |
| Foundation year | 14 | 706 | 0.88 (0.35–2.22) | 0.390 | – | 0.51 | – |
| All programs except psychology | 45 | 2,149 | 0.54 (0.33–0.91) | 0.010 | 5.31 | 3.70 | 2.58 |

#### (b) BIC approximation

| Sample | Participants | Responses | Random slopes: OR (95% CI) | $BF_{01}$ | $BF_{10}$ | Random intercepts: OR (95% CI) | $BF_{10}$ |
|---|---|---|---|---|---|---|---|
| Full sample | 64 | 2,981 | 0.76 (0.51–1.12) | 21.49 | 0.05 | 0.90 (0.72–1.13) | 0.03 |
| Psychology | 19 | 832 | 1.99 (1.18–3.37) | 2.01 | 0.50 | 2.18 (1.47–3.23) | 57.52 |
| Computer science | 22 | 1,001 | 0.67 (0.38–1.18) | 12.84 | 0.08 | 0.71 (0.48–1.05) | 0.13 |
| Business and management | 9 | 442 | 0.15 (0.04–0.62) | 0.98 | 1.02 | 0.23 (0.13–0.41) | > 1,000 |
| Foundation year | 14 | 706 | 0.93 (0.34–2.58) | 26.34 | 0.04 | 0.93 (0.34–2.58) | 0.04 |
| All programs except psychology | 45 | 2,149 | 0.46 (0.28–0.73) | 0.37 | 2.68 | 0.51 (0.38–0.68) | 313.95 |

(a) Bayesian mixed logistic models of accuracy among responses (brms 2.20.4), with difficulty as a fixed effect, crossed random intercepts for participants and triplets, and participant-specific route slopes (Supplementary Methods, equations 1–4). Odds ratios are exponentiated posterior means with 95% credible intervals under the medium prior; $P(I > A)$ is the posterior probability that insight was more accurate than analysis; $n$, participants; Trials, responses; $BF_{10}$ was computed with the Savage–Dickey density ratio under normal priors on the route effect with s.d. 0.5, 1 and 2; –, not fitted. (b) Mixed logistic models of accuracy among responses, with difficulty as a fixed effect and crossed random intercepts for participants and triplets (R 4.3.3, lme4 1.1-35), with and without participant-specific route slopes. Odds ratios compare insight with analysis. Bayes factors were approximated from the Bayesian information criterion[2]; $BF_{01} > 1$ favors the absence of a route effect, and $BF_{10} = 1/BF_{01}$ favors a route effect. Abbreviations: OR, odds ratio; CrI, credible interval; CI, confidence interval; $BF_{01}$ and $BF_{10}$, Bayes factors in favor of the absence and of the presence of a route effect; BIC, Bayesian information criterion; s.d., standard deviation.

#### Sensitivity analysis 1: all responses, including those faster than 3 second

During data cleaning, we removed responses given within 3 seconds (s) of problem onset (660 trials from 58 participants; 445 reported as insight and 215 as analysis) from the analyzed data set (main text, Methods). Because these responses were frequently correct (64.1%) and mostly reported as insight (67.4%), excluding them could bias the comparison between routes. In Sensitivity analysis 1, we repeated all behavioral analyses and the trial-level model of the insight report with all responses. It is reported separately and does not replace the main analysis, which is unchanged.

We added the fast responses from the trial-level E-Prime output. We compared each typed answer with the solution word and took confidence, valence, and arousal from the same output; for the analyzed trials, these ratings matched the cleaned data set in 99.7% of cases. Each fast response received the most frequent difficulty label of its triplet. The data set comprised 4,271 trials and 3,641 responses from 64 participants. We specified all models as in the main analysis, including participant-specific random slopes[3]. We did not analyze physiological measures because, within 3 s of problem onset, the response window overlaps the SCR to the problem itself[1].

With all responses included, 24.5% of trials were answered correctly (easy, 34.5%; medium, 22.4%; hard, 20.3%). Insight and analytic responses did not differ in accuracy (30.2% versus 26.9%; OR 1.10, 95% CI 0.75–1.61, $P = 0.619$). An equivalence test excluded effects larger than a small effect (90% CI 0.80–1.52, $P = 0.015$; Supplementary Fig. 1 and Supplementary Table 6). Route did not interact with difficulty ($\chi^2(2) = 1.10$, $P = 0.578$). Correct insight solutions were faster than correct analytic solutions (3,779 versus 4,473 milliseconds (ms); $P_{Holm} = 0.007$), whereas confidence, pleasantness, and arousal did not differ between routes (all $P_{Holm} =$

1.00). Confidence predicted accuracy equally for both routes (route × confidence, $P = 0.674$) and separated correct responses from errors equally well (type-2 AUROC, 0.84 for both routes; $P = 0.718$). In the trial-level model, faster (OR 1.47, 95% CI 1.25–1.72, $P < 0.001$) and more pleasant solutions (OR 1.32, 95% CI 1.04–1.69, $P = 0.026$) were more often reported as insight. Accuracy alone did not predict an insight report (OR 0.83, $P = 0.429$); with the cues held constant, correct responses were less often reported as insight (OR 0.68, 95% CI 0.51–0.89, $P = 0.005$).

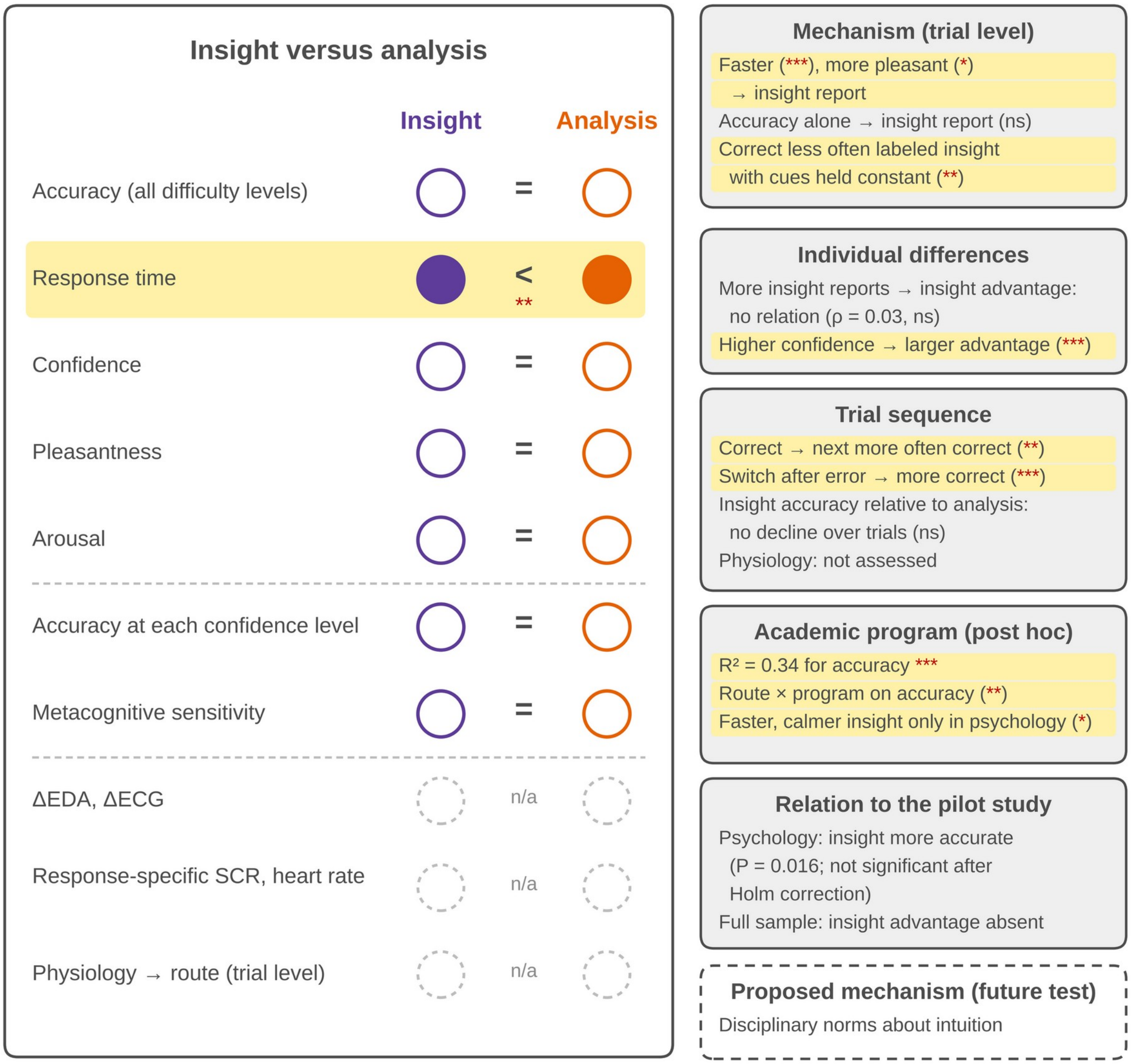


**Supplementary Fig. 1 | Sensitivity analysis 1: summary of findings with all responses, including those faster than 3 s.** The layout mirrors Fig. 8. Left, insight (purple) versus analytic (orange) responses for 3,641 responses from 64 participants, analyzed with the same models as in the main analysis. Filled circles mark measures that differed for correct solutions, and the symbol between the circles indicates the direction; open circles with “=” mark measures that did not differ. Dashed grey circles (n/a) mark physiological measures that were not assessed, because within 3 s the response window overlaps the response to problem onset. Right, the trial-level mechanism and the sources of variation in insight reliability with all responses included. The psychology result in the comparison with the pilot study ($P = 0.016$) did not survive Holm correction across the four programs and is shown without shading. Yellow shading marks statistically significant results; red asterisks: *$P < 0.05$; **$P < 0.01$; ***$P < 0.001$. Supplementary Table 6 compares the estimates with those of the main analysis. Abbreviations: ΔEDA and ΔECG, trial-wise change from baseline in electrodermal activity and in the electrocardiogram signal; SCR, skin-conductance response; $\rho$, Spearman correlation; $R^2$, proportion of between-participant variance in accuracy explained by academic program; ns, not significant.

Supplementary Table 6 | Sensitivity analysis 1: main analysis versus all responses

| Result | Main analysis (responses ≥ 3 s) | Sensitivity analysis 1 (all responses) |
| --- | --- | --- |
| Responses (participants) | 2,981 (64) | 3,641 (64) |
| Accuracy, insight versus analysis | 20.1% versus 21.9%; OR 0.97 [0.69, 1.36], $P = 0.872$ | 30.2% versus 26.9%; OR 1.10 [0.75, 1.61], $P = 0.619$ |
| Equivalence test (bounds OR 0.60–1.68) | 90% CI 0.73–1.29, $P = 0.003$ | 90% CI 0.80–1.52, $P = 0.015$ |
| Route × difficulty (accuracy) | $\chi^2(2) = 3.90$, $P = 0.142$ | $\chi^2(2) = 1.10$, $P = 0.578$ |
| Response time, correct: insight versus analysis | 5,100 versus 5,684 ms; $P_{\text{Holm}} = 0.025$ | 3,779 versus 4,473 ms; $P_{\text{Holm}} = 0.007$ |
| Confidence, valence, arousal, correct: route | all $P_{\text{Holm}} = 0.98$ | all $P_{\text{Holm}} = 1.00$ |
| Confidence → accuracy (OR per point; route × confidence $P$) | 2.04; $P = 0.985$ | 2.22; $P = 0.674$ |
| Confidence AUROC (insight; analysis; route $P$) | 0.83; 0.84; $P = 0.894$ | 0.84; 0.84; $P = 0.718$ |
| Insight report: speed (OR) | 1.41 [1.23, 1.62], $P < 0.001$ | 1.47 [1.25, 1.72], $P < 0.001$ |
| Insight report: pleasantness (OR) | 1.38 [1.06, 1.79], $P = 0.017$ | 1.32 [1.04, 1.69], $P = 0.026$ |
| Insight report: arousal (OR) | 0.92 [0.82, 1.04], $P = 0.174$ | 0.89 [0.79, 1.01], $P = 0.078$ |
| Insight report: accuracy alone; with cues (OR) | 0.84 ($P = 0.379$); 0.66 ($P = 0.007$) | 0.83 ($P = 0.429$); 0.68 ($P = 0.005$) |
| Program: $R^2$ for accuracy; route × program (accuracy) | 0.40; $\chi^2(3) = 20.4$, $P < 0.001$ | 0.34; $\chi^2(3) = 12.4$, $P = 0.006$ |
| Psychology: insight versus analysis accuracy (OR) | 1.98, $P_{\text{Holm}} = 0.006$ | 2.00, $P = 0.016$, $P_{\text{Holm}} = 0.064$ |
| Business and management: insight versus analysis accuracy (OR) | 0.30, $P_{\text{Holm}} = 0.020$ | 0.38, $P = 0.050$, $P_{\text{Holm}} = 0.149$ |
| Psychology: faster; calmer insight ($P_{\text{Holm}}$) | $< 0.001$; 0.017 | 0.024; 0.017 |
| Insight frequency × insight advantage ($\rho$) | $-0.46$, $P < 0.001$ | 0.03, $P = 0.81$ |
| Confidence × insight advantage ($\rho$) | 0.40, $P = 0.001$ | 0.44, $P < 0.001$ |
| Accuracy over the task (OR per s.d.); route × position (OR) | 1.14, $P = 0.004$; 0.81, $P = 0.020$ | 1.20, $P = 0.004$; 0.91, $P = 0.194$ |
| Correct → next correct (OR); staying after error (OR) | 1.63, $P = 0.001$; 0.64, $P = 0.002$ | 1.46, $P = 0.004$; 0.64, $P < 0.001$ |
| Physiology (SCR, heart rate, EDA, ECG) | Reported in main text | Not assessed |

Main analysis: responses given within 3 s of problem onset excluded, as in the analyzed data set. Sensitivity analysis 1: all responses, including the 660 responses faster than 3 s. Both analyses used the same models: logistic GEE for accuracy (adjusted for difficulty and program), linear mixed-effects models with participant-specific route and accuracy slopes for response time and ratings, and mixed logistic models with participant-specific cue slopes for the insight report. Physiological measures were not assessed in Sensitivity analysis 1 because the response window of fast responses overlaps the response to problem onset. Abbreviations: GEE, generalized estimating equations; OR, odds ratio; CI, confidence interval; AUROC, area under the receiver operating characteristic curve; ρ, Spearman correlation; $R^2$, proportion of between-participant variance in accuracy explained by program; s.d., standard deviation; SCR, skin-conductance response; EDA, electrodermal activity; ECG, electrocardiogram; s, seconds; $P_{\text{Holm}}$, Holm-corrected $P$ value.

Program and sequential effects were preserved. Program explained 34% of the between-participant variance in accuracy and moderated the route effect on accuracy (Wald $\chi^2(3) = 12.4$, $P = 0.006$). Insight was more accurate than analysis among psychology students (OR 2.00, 95% CI 1.14–3.52, $P = 0.016$, $P_{\text{Holm}} = 0.064$), and only psychology students showed faster and calmer insight solutions ($P_{\text{Holm}} = 0.024$ and 0.017). After a correct response, a correct response on the next trial was more likely (OR 1.46, $P = 0.004$). After an error, switching routes was followed by higher accuracy (21.7% versus 14.8%; OR for staying 0.64, $P < 0.001$). Participants with higher confidence showed a greater insight advantage ($\rho = 0.44$, $P < 0.001$).

Two secondary results depended on excluding fast responses. With fast responses included, insight frequency was not associated with the insight advantage ($\rho = 0.03$, $P = 0.81$; main analysis, $\rho = -0.46$). Insight accuracy did not decline relative to analytic accuracy over the task (route × position, OR 0.91, $P = 0.194$; main analysis, OR 0.81, $P = 0.020$). Fast responses were mostly correct insight responses, and including them shifts these participant-level and time-on-task estimates; we report both analyses for transparency.

#### Robustness to script issues

Quality control identified two script issues, which the earlier preprint on this sample does not describe4. We tested each using the trial-level E-Prime output, which records the cue words of every trial (available for 63 of 64 participants; Supplementary Table 7). First, the script presented five triplets twice; most second presentations had been removed during cleaning. Excluding the remaining 16 left the results unchanged (insight versus analysis, OR 0.97, 95% CI 0.69–1.35, $P = 0.838$; psychology students, OR 1.94, 95% CI 1.26–2.99; SCR and heart-rate responses after correct solutions, $b = 0.12$, $P = 0.007$, and $b = 0.63$ beats per minute, $P = 0.014$). Second, we reconstructed difficulty labels after data collection. All models included difficulty, and we estimated route effects within each level (Supplementary Table 4). Replacing the labels with each triplet’s normative 15-s solution rate[4], which avoids categorizing a continuous measure[5], gave the same result (OR 0.90, 95% CI 0.65–1.26, $P = 0.551$; route × normative solution rate, $P = 0.465$). The observed solution rate of each triplet correlated with its normative rate (Spearman $\rho = 0.49$). The reconstructed labels did not follow a single cut-off of the normative rates, and 55 trials (1.5%) carried a label that differed from the one the same triplet received for most participants. Assigning each triplet its most frequent label (OR 0.90, 95% CI 0.65–1.25, $P = 0.535$) or labels defined by tertiles of the normative rates (cut-offs, 20.7% and 35%; OR 0.89, 95% CI 0.64–1.24, $P = 0.489$) gave the same result. To remove dependence on labels altogether, we fitted mixed logistic models with crossed random intercepts for participants and triplets, which estimate each triplet’s difficulty from the data[6,7]. Insight was not more accurate than analysis in these models (OR 0.82, 95% CI 0.64–1.04, $P = 0.102$). The same held when the normative rate was added as a covariate (OR 0.81, 95% CI 0.64–1.03, $P = 0.089$) and when route slopes varied across participants and triplets (OR 0.78, 95% CI 0.51–1.19, $P = 0.244$)[3]. These odds ratios are conditional on participant and triplet and not on the scale of the equivalence bounds; the equivalence test refers to the GEE estimate. A specification curve analysis[8,9] combined every reasonable analytic choice: five treatments of difficulty, inclusion or exclusion of responses faster than 3 s, exclusion of none or of the first 4 or 12 trials, and adjustment for program or not. Across all 60 specifications, the odds ratio for insight versus analysis ranged from 0.86 to 1.14 (median 1.00), and none showed a significant difference (Supplementary Fig. 2). To test for practice effects, we excluded each participant’s first 4 or 12 trials; this did not change the route comparison (OR 0.98, $P = 0.889$; OR 0.88, $P = 0.463$) or the physiological accuracy effects (all $P \leq 0.041$). The physiological models gave the same results when we took trial position from the full E-Prime sequence rather than from the retained trials (random-intercept models; SCR and heart rate after correct solutions, $P = 0.009$ and $P = 0.013$; route × trial position on SCR, $P = 0.013$; accuracy × trial position, $P = 0.044$). Restricting the route comparison to confident responses left it unchanged (confidence ≥ 5: OR 1.20, 95% CI 0.89–1.61, $P = 0.242$; confidence ≥ 7: OR 1.06, 95% CI 0.82–1.37, $P = 0.654$).

#### Supplementary Table 7 | Robustness to script issues

| Analysis | Contrast | Estimate (95% CI) | $P$ |
| --- | --- | --- | --- |
| Main analysis (3,611 trials) | Insight versus analysis | 0.97 (0.69–1.36) | 0.872 |
| | Insight versus analysis, psychology | 1.98 (1.30–3.01) | 0.006† |
| | Insight versus analysis, business and management | 0.30 (0.13–0.72) | 0.020† |
| Repeated triplets excluded (16 trials) | Insight versus analysis | 0.97 (0.69–1.35) | 0.838 |
| | Insight versus analysis, psychology | 1.94 (1.26–2.99) | 0.003 |
| Normative solution rate instead of difficulty labels | Insight versus analysis | 0.90 (0.65–1.26) | 0.551 |
| First 4 trials of each participant excluded | Insight versus analysis | 0.98 (0.70–1.37) | 0.889 |
| First 12 trials of each participant excluded | Insight versus analysis | 0.88 (0.62–1.25) | 0.463 |
| Confident responses only | Confidence ≥ 5 | 1.20 (0.89–1.61) | 0.242 |
| | Confidence ≥ 7 | 1.06 (0.82–1.37) | 0.654 |
| Physiology after correct solutions (b) | SCR, main analysis | 0.12 (0.03–0.21) | 0.009 |
| | SCR, repeated triplets excluded | 0.12 (0.03–0.22) | 0.007 |
| | Heart rate (bpm), main analysis | 0.63 (0.13–1.12) | 0.013 |
| | Heart rate (bpm), repeated triplets excluded | 0.63 (0.13–1.12) | 0.014 |

Estimates are odds ratios for accuracy contrasts and unstandardized coefficients (b) for physiology. Accuracy contrasts are logistic GEE (exchangeable correlation, clustered by participant) adjusted for difficulty and program, except the normative-rate model, which replaced the difficulty labels with each triplet’s normative 15-s solution rate[4]. Physiological contrasts are linear mixed-effects models of the response-specific measures with route, accuracy, and trial number and a random participant intercept ($b$, correct minus error; SCR in log units); Supplementary Table 2 gives the primary estimates with participant-specific slopes. †$P_{\text{Holm}}$ across the four programs. Repeated triplets and normative rates were identified from the trial-level E-Prime output (63 of 64 participants). Abbreviations: GEE, generalized estimating equations; CI, confidence interval; SCR, skin-conductance response; bpm, beats per minute.

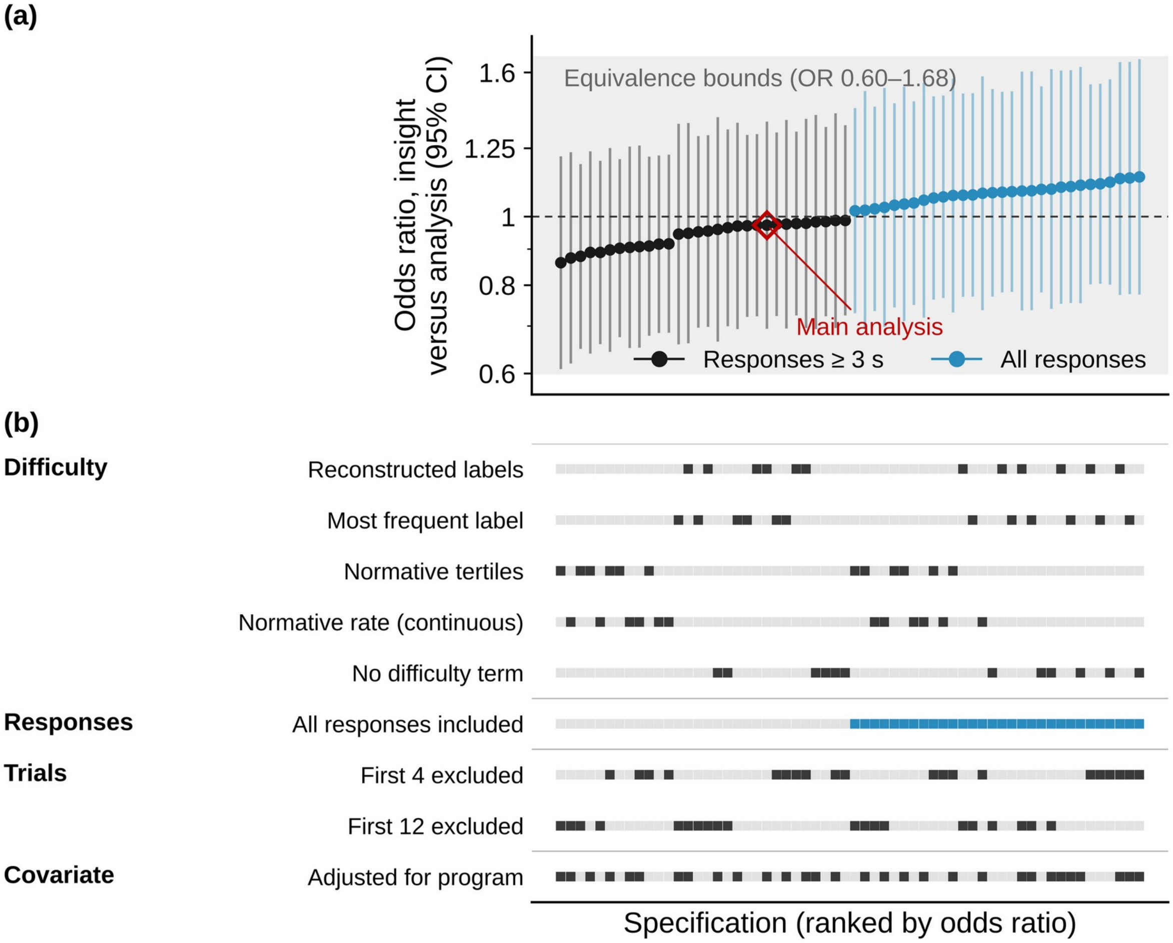


**Supplementary Fig. 2 | Specification curve analysis of the accuracy comparison between insight and analytic responses.** (a) Odds ratio (OR) for insight versus analysis (logistic generalized estimating equations with participant clusters) and its 95% confidence interval (CI) for each of 60 specifications, ranked by OR. Black, specifications that excluded responses faster than 3 seconds (s); blue, specifications that included all responses. The red diamond marks the specification of the main analysis, the grey band marks the equivalence bounds (OR 0.60–1.68), and the dashed line marks equal accuracy. (b) Analytic choices in each specification (dark squares): treatment of difficulty (reconstructed labels; each triplet’s most frequent label; tertiles of the normative 15-s solution rate; the normative rate as a continuous covariate; no difficulty term), inclusion of responses faster than 3 s (scored by comparison with the solution word), exclusion of the first 4 or 12 trials, and adjustment for academic program. No specification showed a significant difference between insight and analysis (all $P \geq 0.396$; 2,355–3,641 trials), and every 95% CI lay within the equivalence bounds.

#### Better- and lower-performing participants

We estimated route effects within participants, and they did not interact with difficulty (main text, Results); lower overall accuracy is unlikely to bias the comparison of insight and analytic responses. To test this directly, we repeated the route comparison in the better-performing half of participants (median split on accuracy; 32 participants), who solved 30.7% of all trials, matching the normative rate. Insight and analytic responses did not differ in accuracy in this group (39.5% versus 39.9%; generalized estimating equations (GEE) adjusted for difficulty and program, OR 1.00, 95% CI 0.62–1.61, $P = 0.993$). The same held in the lower-performing half (5.3% versus 6.3%; OR 0.83, $P = 0.472$; route × group, $P = 0.646$) and for easy problems alone (OR 1.04, 95% CI 0.69–1.58, $P = 0.845$). Participants responded on 86.7%, 82.8%, and 79.6% of easy, medium, and hard trials (OR for responding, 0.62, 95% CI 0.47–0.81, $P < 0.001$). The norms report solution rates, not response rates[4]. The high response rate combined with low accuracy reflects errors given with lower confidence (mean confidence 4.9 for errors versus 7.6 for correct responses), consistent with false insights[10,11].

To characterize the participants behind the median split on accuracy used in this check, we compared the better-performing half (32 participants) with the lower-performing half (32 participants) on participant-level behavior, ratings, physiology, sex, and academic program (Supplementary Table 8). We compared continuous measures with Mann–Whitney tests and Holm-corrected across measures; we compared sex and program with Fisher’s exact tests and $\chi^2$ tests. As the groups are defined by accuracy, differences in measures linked to accuracy, such as confidence, are expected and are not independent findings.

The two halves did not differ in insight frequency, response time, valence, arousal, or trial-wise change in electrodermal activity (EDA) and the electrocardiogram (ECG) signal (all $P_{\text{Holm}} = 1.00$). Better performers responded on fewer trials (median 78.7% versus 93.3%; $P_{\text{Holm}} = 0.017$) and were more confident (6.52 versus 4.99; $P_{\text{Holm}} < 0.001$). Their confidence separated correct responses from errors more strongly (2.59 versus 1.71 scale points; $P = 0.031$, $P_{\text{Holm}} = 0.249$). Their baseline skin conductance tended to be lower (16.9 versus 25.0 µS; $P = 0.010$, $P_{\text{Holm}} = 0.086$). The halves differed in program composition: psychology students were mostly in the better-performing half (15 of 19) and all foundation year students in the lower-performing half (14 of 14). Lower performance was associated with answering on almost every trial and with lower, less discriminating confidence, consistent with more guessing. It was not associated with a different use of insight or with a different physiological response to the task.

**Supplementary Table 8 | Characteristics of better- and lower-performing participants**

| Measure | Better-performing half<br>($n = 32$)<br>median [IQR] | Lower-performing half<br>($n = 32$)<br>median [IQR] | $P$ | $P_{\text{Holm}}$ |
| --- | --- | --- | --- | --- |
| Accuracy (% of trials) | 27.9 | 4.1 | — | — |
| Trials completed | 57 [44, 64] | 63 [55, 66] | 0.047 | 0.328 |
| Trials with a response (%) | 78.7 [71.9, 89.5] | 93.3 [80.8, 100.0] | 0.002 | 0.017 |
| Insight reports (% of responses) | 51.7 [42.7, 61.6] | 53.0 [47.6, 60.5] | 0.648 | 1.000 |
| Median response time (ms) | 6,560 [5,434, 7,758] | 6,877 [5,643, 7,668] | 0.898 | 1.000 |
| Mean confidence (all trials) | 6.52 [5.37, 7.06] | 4.99 [4.46, 5.90] | $<0.001$ | $<0.001$ |
| Mean valence | 4.70 [4.50, 5.23] | 4.70 [4.03, 5.26] | 0.409 | 1.000 |
| Mean arousal | 5.49 [5.14, 6.26] | 5.60 [4.85, 6.67] | 0.587 | 1.000 |
| Baseline EDA (µS) | 16.93 [9.56, 22.46] | 24.96 [19.09, 30.47] | 0.010 | 0.086 |
| EDA change (µS) | 0.004 [−0.024, 0.154] | 0.003 [−0.076, 0.185] | 0.705 | 1.000 |
| ECG change (a.u.) | 0.010 [−0.011, 0.024] | 0.011 [−0.008, 0.022] | 0.914 | 1.000 |
| Confidence gap, correct minus errors | 2.59 [1.81, 3.21] | 1.71 [0.75, 2.78] | 0.031 | 0.249 |
| Females, $n$ (%) | 26 (81) | 19 (59) | 0.099 (Fisher) | — |
| Program, $n$ (PSY / CS / BM / FY) | 15 / 9 / 8 / 0 | 4 / 13 / 1 / 14 | $<0.001$ ($\chi^2(3) = 26.5$) | — |

We defined halves by a median split of each participant’s accuracy across all trials. Continuous measures are participant-level medians with interquartile ranges, compared with Mann–Whitney tests and Holm-corrected across the 11 continuous measures. Age was not compared, as participants were of similar age (median 20 years, range 18–26). Confidence gap: mean confidence for correct responses minus errors (participants with at least one of each). EDA and ECG changes are trial minus baseline. PSY, psychology; CS, computer science; BM, business and management; FY, foundation year. Abbreviations: IQR, interquartile range; EDA, electrodermal activity; ECG, electrocardiogram; a.u., arbitrary units; µS, microsiemens; $P_{\text{Holm}}$, Holm-corrected $P$ value.

#### Cues to correctness

The type-2 area under the receiver operating characteristic curve (AUROC) gives the probability that a randomly chosen correct response has a higher cue value than a randomly chosen error (chance, 0.5)[12]. Confidence discriminated well for insight (AUROC = 0.83, 43 participants) and analytic responses (0.84, 39 participants; both $P < 0.001$), with no route difference ($P = 0.894$; Fig. 4c and Supplementary Table 9). Response time (0.71 for both routes) and valence (insight, 0.69; analysis, 0.71) discriminated above chance (all $P < 0.001$). Response time was a weaker cue than confidence (pooled over routes, 0.70 versus 0.83; paired $t(49) = 7.33$, $P < 0.001$). Arousal (0.57 and 0.55; both $P \geq 0.055$) and ECG change (0.49 for both; both $P \geq 0.715$) did not discriminate above chance. EDA change discriminated weakly for analytic responses only (insight, 0.53, $P = 0.271$; analysis, 0.56, $P = 0.017$). The SCR and heart-rate responses after the solution showed the same pattern (analysis, 0.56 and 0.55, $P = 0.0499$ and $P = 0.019$; insight, 0.55 and 0.52, $P = 0.086$ and $P = 0.548$; Fig. 4c). No cue differed between routes (all $P \geq 0.090$). In a trial-level model with all three ratings, only confidence predicted accuracy (OR per scale point 2.15, 95% CI 1.86–2.48, $P < 0.001$; valence and arousal, both $P \geq 0.512$). Response time added a modest independent contribution (OR 0.77 per within-participant standard deviation (s.d.), $P < 0.001$).

#### Supplementary Table 9 | Type-2 AUROC for all cues

| Cue | Insight AUROC, mean (s.d.); $n$ | $P$ (versus chance, 0.5) | Analytic AUROC, mean (s.d.); $n$ | $P$ (versus chance, 0.5) | $P$ (insight versus analysis) |
| --- | --- | --- | --- | --- | --- |
| Confidence | 0.83 (0.14), 43 | <0.001 | 0.84 (0.13), 39 | <0.001 | 0.894 |
| Response time (faster = correct) | 0.71 (0.16), 43 | <0.001 | 0.71 (0.17), 39 | <0.001 | 0.772 |
| Valence (more pleasant = correct) | 0.69 (0.21), 43 | <0.001 | 0.71 (0.18), 39 | <0.001 | 0.688 |
| Arousal (calmer = correct) | 0.57 (0.22), 43 | 0.055 | 0.55 (0.22), 39 | 0.136 | 0.624 |
| ΔEDA (larger = correct) | 0.53 (0.17), 42 | 0.271 | 0.56 (0.16), 38 | 0.017 | 0.344 |
| ΔECG (larger = correct) | 0.49 (0.17), 40 | 0.716 | 0.49 (0.16), 38 | 0.728 | 0.903 |
| SCR after the solution (larger = correct) | 0.55 (0.17), 42 | 0.086 | 0.56 (0.17), 38 | 0.0499 | 0.994 |
| ΔHeart rate after the solution (larger = correct) | 0.52 (0.17), 37 | 0.548 | 0.55 (0.12), 35 | 0.019 | 0.103 |

AUROCs were computed for participants with at least two correct responses and two errors per route, compared with 0.5 by one-sample $t$-tests and between routes by paired $t$-tests in participants contributing both. SCR and heart-rate change were taken from the response-specific analysis (Supplementary Table 2). Abbreviations: AUROC, type-2 area under the receiver operating characteristic curve; s.d., standard deviation; ΔEDA and ΔECG, trial-wise change in electrodermal activity and in the electrocardiogram signal; SCR, skin-conductance response.

#### Trial-level model of the insight report

Supplementary Fig. 3 shows the odds ratios of the trial-level model of the insight report for all responses, for errors only, and for correct responses only.

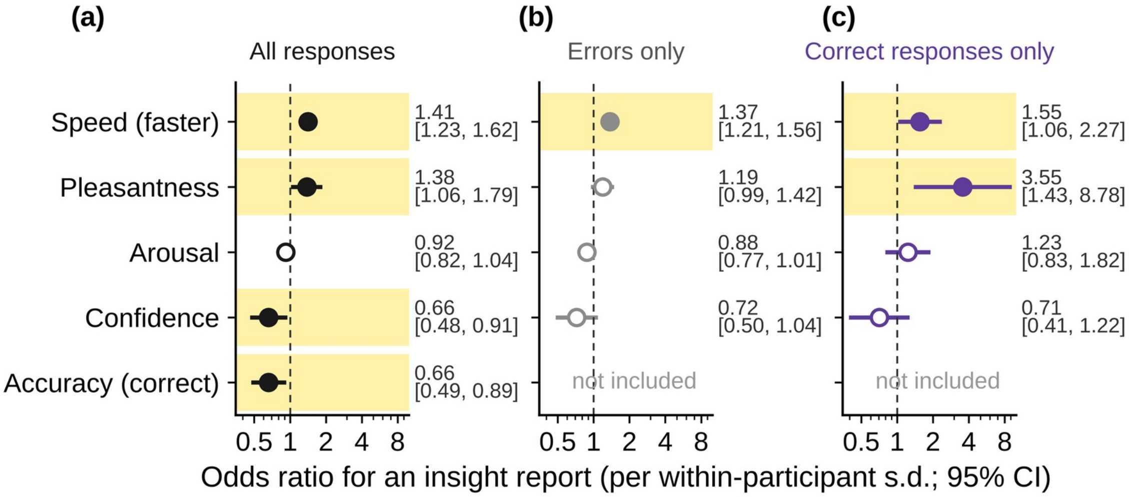


**Supplementary Fig. 3 | Trial-level model of the insight report.** Odds ratios (OR) with 95% confidence intervals (CI; values on the right of each panel) from mixed logistic models predicting an insight report from response speed (faster responses), pleasantness (reversed valence), arousal, confidence, and accuracy. Cues were standardized within participants; OR are per within-participant standard deviation. The models included random intercepts for participants and triplets and participant-specific slopes for each cue (components estimated as zero removed). (a) All responses (2,871 trials, 62 participants). (b) Errors only (2,275 trials). (c) Correct responses only (596 trials, 58 participants). Accuracy was included only in the model of all responses. Filled symbols and yellow bands mark $P < 0.05$, open symbols mark non-significant effects, and the dashed line marks OR = 1.

#### Robustness of individual differences

Both associations were robust (Fig. 5e, f and Supplementary Table 10). Bootstrap 95% CIs excluded zero (insight frequency, $\rho = -0.46$, −0.67 to −0.20; confidence, $\rho = 0.40$, 0.15 to 0.62). Trial-level models without difference scores showed that the association between insight and accuracy weakened with insight frequency (cross-level interaction OR 0.56 per s.d., 95% CI 0.41–0.77, $P < 0.001$) and strengthened with mean confidence (OR 2.08, 95% CI 1.48–2.92, $P < 0.001$). Participant measures were reliable (split-half: insight frequency, 0.81; accuracy, 0.89; insight advantage, 0.81; SCR and heart-rate responses after the solution, 0.95 and 0.77; Fig. 5f). Participants whose SCR or heart rate tracked accuracy (AUROC pooled over routes: 0.56 and 0.57, $P = 0.005$ and $P = 0.002$) were not more metacognitively sensitive. Physiological and confidence AUROCs were unrelated for the SCR ($\rho = 0.02$), and the inverse relation for heart rate did not survive Holm correction ($\rho = -0.34$, 95% CI −0.61 to −0.03; $P_{\text{Holm}} = 0.059$). Neither physiological AUROC was related to the insight advantage (both $|\rho| \leq 0.12$; Fig. 5e and Supplementary Table 10). Stable differences between participants accounted for 59% of the variance in arousal and 39% in valence, but only 11% of the variance in the tendency to report insight (Supplementary Fig. 4). Participants were of similar age (18–26 years), and age was unrelated to accuracy, insight frequency, and insight advantage (all $P \geq 0.53$).

**Supplementary Table 10 | Robustness of the individual-difference findings (statistics for Fig. 5e, f)**

| Analysis | Estimate [95% CI] | *P* |
| --- | --- | --- |
| Bootstrap: insight frequency × insight advantage (ρ) | −0.46 [−0.67, −0.20] | — |
| Bootstrap: mean confidence × insight advantage (ρ) | 0.40 [0.15, 0.62] | — |
| Bootstrap: mean confidence × accuracy (ρ) | 0.54 [0.32, 0.69] | — |
| Bootstrap: insight frequency × accuracy (ρ) | −0.11 [−0.35, 0.13] | — |
| Cross-level GEE: route × insight frequency (OR per s.d.) | 0.56 [0.41, 0.77] | <0.001 |
| Cross-level GEE: route × mean confidence (OR per s.d.) | 2.08 [1.48, 2.92] | <0.001 |
| Mixed logistic model: route × insight frequency (logit, posterior mean ± s.d.) | −0.64 ± 0.07 | — |
| Permutation null: insight frequency × insight advantage (ρ; null 95% range) | −0.46 [−0.25, 0.28] | <0.001 |
| Permutation null: mean confidence × insight advantage (ρ; null 95% range) | 0.40 [−0.25, 0.25] | 0.001 |
| Split-half reliability: insight frequency / accuracy / insight advantage | 0.81 / 0.89 / 0.81 | — |
| Bootstrap: SCR AUROC × confidence AUROC (ρ) | 0.02 [−0.28, 0.31] | 0.890 |
| Bootstrap: heart-rate AUROC × confidence AUROC (ρ) | −0.34 [−0.61, −0.03] | 0.015 |
| Bootstrap: SCR AUROC × insight advantage (ρ) | 0.06 [−0.20, 0.31] | 0.666 |
| Bootstrap: heart-rate AUROC × insight advantage (ρ) | 0.12 [−0.13, 0.36] | 0.397 |
| Split-half reliability: SCR / heart-rate response after the solution | 0.95 / 0.77 | — |
| Split-half reliability: confidence / valence / arousal | 0.96 / 0.95 / 0.98 | — |

Bootstrap intervals are percentile intervals from 5,000 resamples of participants. Cross-level models are trial-level logistic GEE adjusted for difficulty and program. The mixed logistic model included participant-specific intercepts and route slopes (variational Bayes). Split-half reliabilities are Spearman–Brown corrected. Physiological AUROCs are pooled over routes (participants with at least two correct responses and two errors: SCR, 56; heart rate, 51); P values for these correlations are uncorrected. Abbreviations: ρ, Spearman correlation; CI, confidence interval; GEE, generalized estimating equations; OR, odds ratio; AUROC, type-2 area under the receiver operating characteristic curve; SCR, skin-conductance response.

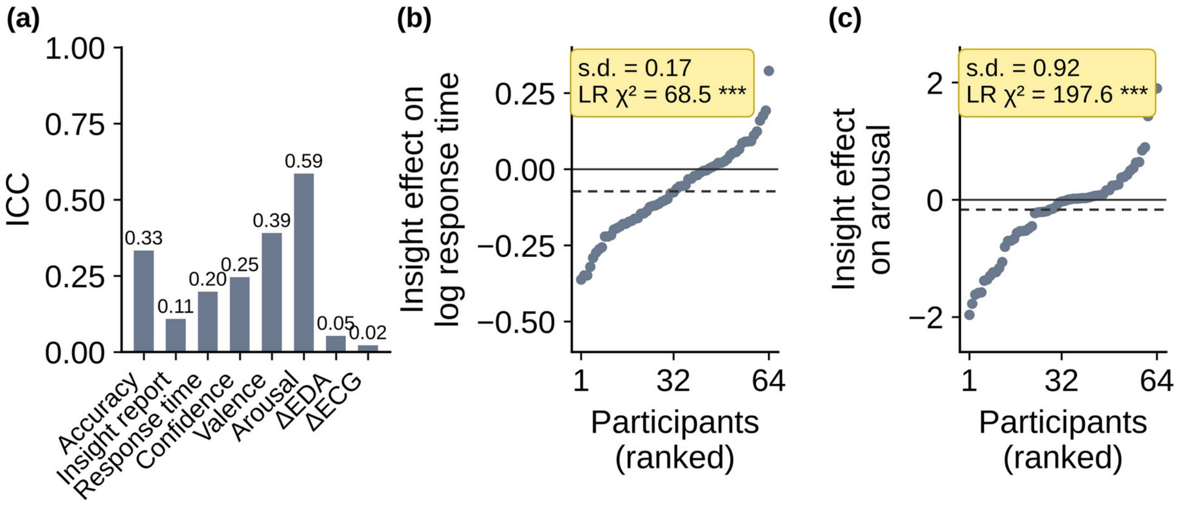


**Supplementary Fig. 4 | Stable individual differences and participant-specific route effects.** (a) Intraclass correlation coefficients (ICC)[13]: the proportion of variance attributable to stable differences between participants (latent scale for accuracy and insight reports). The trial-wise change (Δ) from baseline in electrodermal activity (EDA) and in the electrocardiogram (ECG) signal is shown as ΔEDA and ΔECG. (b, c)

Participant-specific effects of insight on log response time (b) and arousal (c) from random-slope models, ranked across the 64 participants; the solid line marks zero, and the dashed line marks the mean effect. Annotations give the standard deviation (s.d.) of the participant-specific slopes and the likelihood-ratio (LR) test comparing models with and without them. Yellow boxes highlight statistically significant results: ***$P < 0.001$.

#### Trial position and the pilot study’s trial-level contrast

Insight accuracy declined relative to analytic accuracy over the course of the task (route × position, OR 0.81, $P = 0.020$). It fell from 25.0% versus 19.1% in the first 12 trials to 5.3% versus 19.6% in trials 61–71 (32 participants). Response rates, insight frequency, and response times remained stable ($P = 0.140$, 0.487, and 0.245; Fig. 6b). In models with participant-specific slopes for route, accuracy, and trial position, the pleasantness difference between insight and analytic responses decreased (b = 0.09, $P = 0.031$). The route differences in confidence and arousal did not change ($P = 0.159$ and $P = 0.756$). Physiological responses changed over the course of the task. SCRs after insight solutions were larger than after analytic solutions in the first 24 trials (b = 0.13 within-participant s.d., 95% CI 0.01 to 0.25, $P = 0.028$) but habituated faster (route × trial, $b = -0.11$, 95% CI −0.19 to −0.03, $P = 0.005$). In contrast, the difference between correct responses and errors increased over the course of the task (accuracy × trial, $b = 0.10$, 95% CI 0.00 to 0.20, $P = 0.043$; Fig. 6c, d). SCRs at problem onset habituated within the first few trials, and the heart-rate response at onset declined across the task (all trials, $P = 0.013$; Supplementary Fig. 5a, b). Both patterns match the habituation of orienting responses to repeated task events[14–16], and the heart-rate increase after problem onset matches the cardiac acceleration that accompanies effortful mental tasks[17], which supports the validity of the recordings. In the trial-level analysis that followed the pilot study’s contrast, EDA and ECG change, standardized within participants, did not predict insight relative to unanswered trials (EDA, OR 1.09, 95% CI 0.96–1.24, $P = 0.182$; ECG, OR 1.02, 95% CI 0.93–1.12, $P = 0.709$). Nor did they predict insight relative to analytic responses (both $P \geq 0.237$) or whether a response was given (both $P \geq 0.153$), regardless of difficulty (all interaction $P \geq 0.074$) and for easy problems alone (all $P \geq 0.124$). SCR amplitude and heart-rate change after problem onset, from the response-specific analysis, likewise did not predict insight relative to unanswered trials (SCR, OR 0.98, 95% CI 0.89–1.07, $P = 0.598$; heart rate, OR 0.94, 95% CI 0.85–1.03, $P = 0.157$). Nor did they predict insight relative to analytic responses (both $P \geq 0.153$).

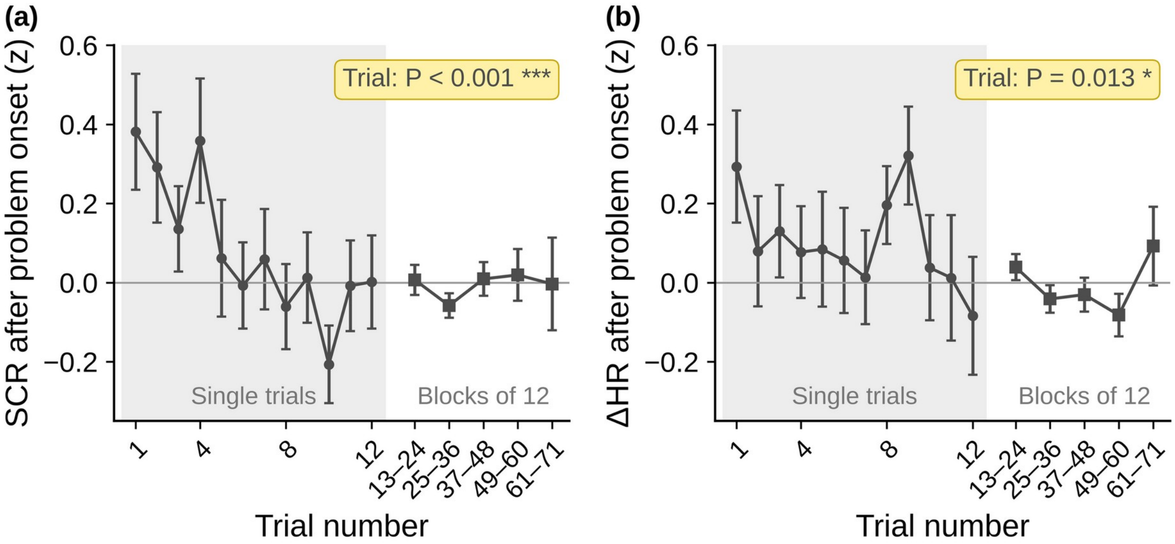


**Supplementary Fig. 5 | Habituation of physiological responses at problem onset.** (a) Skin-conductance response (SCR) amplitude after problem onset (log-transformed and standardized within participants, z). (b) Heart-rate change (ΔHR) after problem onset relative to the preceding second (standardized within participants, z). Both panels show single trials 1–12 (grey shading) and blocks of 12 trials thereafter (squares); trials 61–71 include 32 participants. Values are participant means ± standard error of the mean. Annotations give the effect of trial position (a, linear mixed-effects model of SCR amplitude across all 3,555 trials; b, regression with participant-clustered standard errors, adjusted for difficulty). Both responses decreased over the first trials, as expected for orienting responses to repeated events. Yellow boxes highlight statistically significant results: *$P < 0.05$; ***$P < 0.001$.

#### Sequential effects

Accuracy was associated with the outcome of the preceding trial (Fig. 6e). These models adjusted for each participant’s accuracy on all other trials, difficulty, and trial position. After a correct response, the next response was more likely to be correct (OR 1.63, 95% CI 1.20–2.19, $P = 0.001$), whether reached by insight (OR 1.46, $P = 0.018$) or by analysis (OR 1.67, $P = 0.013$). The outcome two trials back was not associated with accuracy (OR 0.96, $P = 0.81$). The route itself did not persist (staying after insight, OR 1.16, $P = 0.21$), and participants retained the same route equally often after correct responses and errors (55.1% versus 56.4%; $P = 0.73$). Route continuity, in contrast, was associated with accuracy (Fig. 6f). After an error, switching routes was followed by higher accuracy than staying (16.6% versus 12.1%; OR for staying 0.64, 95% CI 0.49–0.85, $P = 0.002$). After a correct response, staying was not followed by reliably higher accuracy (OR 1.41, $P = 0.194$; previous outcome × route continuity, OR 2.24, 95% CI 1.17–4.26, $P = 0.014$). Insight frequency, response time, and ratings did not differ between a participant’s first, second, and later correct solutions (all $P \geq 0.12$). Physiology did not carry over between trials. SCR amplitude and heart-rate change at the onset of the next problem did not depend on whether the previous response was correct ($P = 0.795$ and $P = 0.784$) or reported as insight (both $P \geq 0.164$). The SCR and heart-rate responses after a solution did not predict accuracy on the next trial (OR 0.98, $P = 0.784$; OR 0.97, $P = 0.664$), alone or in interaction with the previous outcome (both $P \geq 0.339$).

#### Academic program

Insight was more accurate than analysis in psychology students (45.0% versus 29.2%; OR 1.98, 95% CI 1.30–3.01, $P_{\text{Holm}} = 0.006$) and less accurate in business and management students (17.1% versus 40.7%; OR 0.30, 95% CI 0.13–0.72, $P_{\text{Holm}} = 0.020$). It did not differ in accuracy from analysis in computer science and foundation year students (both $P_{\text{Holm}} = 0.727$), as reported descriptively for this sample[18]. In models with participant-specific route and accuracy slopes, route differences in response time and arousal were confined to psychology students (Fig. 7b, e). In this group, insight responses were about 17% faster ($b = -0.19$ log ms, $P_{\text{Holm}} < 0.001$) and calmer ($b = -0.61$, $P_{\text{Holm}} = 0.017$). They were more pleasant ($b = -0.60$, $P = 0.049$, $P_{\text{Holm}} = 0.196$) and given with more confidence ($b = 0.55$, $P = 0.086$, $P_{\text{Holm}} = 0.346$). No other program showed a route difference in response time, confidence, valence, or arousal (all $P_{\text{Holm}} \geq 0.41$). Route interacted with program for response time (likelihood-ratio $\chi^2(3) = 8.60$, $P = 0.035$) and arousal ($\chi^2(3) = 10.06$, $P = 0.018$) but not for confidence ($\chi^2(3) = 6.43$, $P = 0.092$) or valence ($\chi^2(3) = 4.94$, $P = 0.18$). With random intercepts only, psychology had $P_{\text{Holm}} < 0.001$ for all four measures, and computer science and foundation year students showed lower confidence for insight ($P_{\text{Holm}} \leq 0.012$). EDA change did not differ between routes in any program (all $P_{\text{Holm}} \geq 0.858$; Fig. 7f). ECG change was lower for insight in foundation year students only ($b = -0.020$, $P_{\text{Holm}} = 0.037$; Fig. 7g), and only for errors (Supplementary Fig. 6).

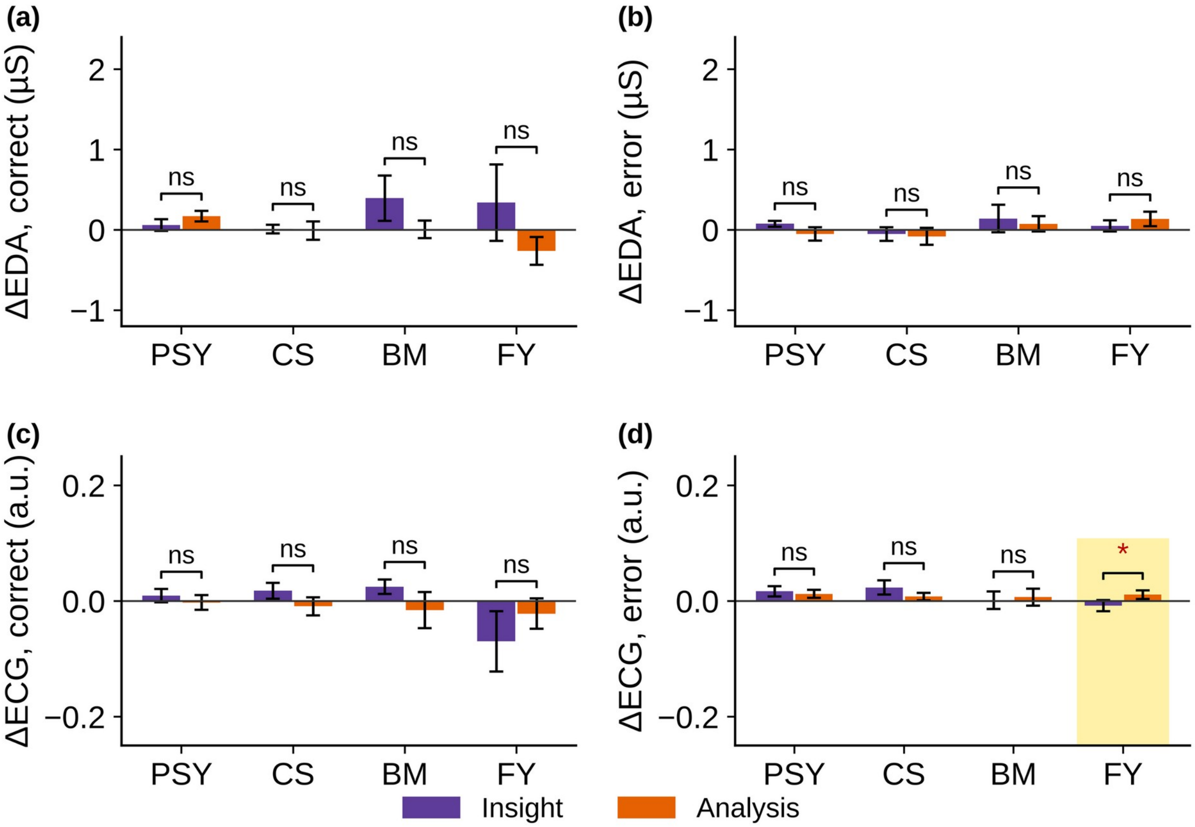


**Supplementary Fig. 6 | Program effects on physiology for correct responses and errors.** Trial-wise change (Δ) from baseline in electrodermal activity (EDA; ΔEDA in a, b; microsiemens, µS) and in the electrocardiogram signal (ECG; ΔECG in c, d; arbitrary units, a.u.) for insight (purple) and analytic (orange)

responses in each academic program (PSY, psychology; CS, computer science; BM, business and management; FY, foundation year), shown separately for correct responses (a, c) and errors (b, d). Estimates are adjusted for difficulty and shown ± participant-clustered standard error. Brackets give Holm-corrected route differences within programs (*$P < 0.05$; ns, not significant). Yellow shading highlights statistically significant comparisons.

Error rates mirrored accuracy, ranging from 50.3 ± 5.1% of responses in psychology to 84.7 ± 4.3% in foundation year students (Wald $\chi^2(3) = 103.7$, $P < 0.001$). Omission rates did not differ between programs ($\chi^2(3) = 2.80$, $P = 0.424$). Program differences in accuracy and the route × program interaction remained after adjustment for age and sex ($\chi^2(3) = 121.6$ and 20.9, both $P < 0.001$; Supplementary Table 11).

##### Supplementary Table 11 | Program differences adjusted for age and sex

| Program | $n$ | Mean age (years) | Females (%) | Accuracy OR versus foundation year [95% CI], $P$ |
|---|---|---|---|---|
| Psychology | 19 | 20.2 | 62.6 | 21.80 [12.31, 38.62], <0.001 |
| Computer science | 22 | 19.7 | 84.3 | 8.10 [4.14, 15.87], <0.001 |
| Business and management | 9 | 19.4 | 56.7 | 17.08 [9.06, 32.21], <0.001 |
| Foundation year | 14 | 19.8 | 61.2 | reference |

Logistic GEE of accuracy (all trials) with program, standardized age, sex and difficulty. Program effect: Wald $\chi^2(3) = 121.6$, $P < 0.001$. Females versus males: OR 2.36 [1.46, 3.83], $P < 0.001$. Age (per s.d.): OR 1.06, $P = 0.533$. The route × program interaction for accuracy remained after adjustment (Wald $\chi^2(3) = 20.9$, $P < 0.001$). Age and sex percentages are trial-weighted. Abbreviations: GEE, generalized estimating equations; OR, odds ratio; CI, confidence interval; s.d., standard deviation.

##### Robustness to the exclusion of each academic program

As two programs contributed few participants (business and management, 9; foundation year, 14), we repeated the key analyses after excluding each program in turn (Supplementary Table 12). These analyses comprised the route effect on accuracy (GEE), the route effects on response time, valence, arousal, and confidence for correct responses (linear mixed-effects models), and the route × confidence interaction on accuracy (GEE, specified as in the main analysis).

Insight was not more accurate than analysis in any subset. Accuracy did not differ between routes after excluding computer science, business and management, or foundation year students (all $P \geq 0.135$), and insight was less accurate than analysis after excluding psychology students (OR 0.60, $P = 0.012$). Confidence predicted accuracy equally for both routes in every subset (route × confidence, all $P \geq 0.708$). In models with participant-specific route and accuracy slopes, correct insight solutions were faster than correct analytic solutions in every subset (all $P \leq 0.013$) except after excluding psychology students ($P = 0.179$). Pleasantness, arousal, and confidence of correct solutions did not differ between routes in any subset (all $P \geq 0.195$). As the business and management result rested on nine participants, we refitted the accuracy model for this group nine times, each time excluding one participant. Insight remained less accurate than analysis in every fit (OR 0.19–0.36, all $P \leq 0.025$), and eight of the nine participants were less accurate with insight than with analysis. When we analyzed computer science and business and management students together ($n = 31$), insight was less accurate than analysis (OR 0.59, 95% CI 0.39–0.89, $P = 0.012$). Computer science students alone showed no difference (OR 0.83, 95% CI 0.55–1.24, $P = 0.364$); the combined effect reflects the business and management students (Supplementary Table 12).

**Supplementary Table 12 | Key results after excluding each academic program, and checks of the business and management result**

| Program excluded | $n$ | Accuracy, insight versus analysis<br>OR ($P$) | Response time<br>b, log ms ($P$) | Valence<br>$b$ ($P$) | Arousal<br>$b$ ($P$) | Confidence<br>$b$ ($P$) | Route × confidence on accuracy<br>$P$ |
| --- | --- | --- | --- | --- | --- | --- | --- |
| None (all programs) | 64 | 0.97 (0.872) | −0.11 (0.006) | −0.16 (0.325) | −0.05 (0.734) | −0.22 (0.393) | 0.985 |
| Psychology | 45 | 0.60 (0.012) | −0.07 (0.179) | −0.05 (0.804) | 0.21 (0.278) | −0.38 (0.251) | 0.808 |
| Computer science | 42 | 1.06 (0.816) | −0.12 (0.013) | −0.25 (0.195) | −0.19 (0.255) | −0.22 (0.493) | 0.929 |
| Business and management | 55 | 1.28 (0.135) | −0.13 (0.004) | −0.19 (0.312) | −0.03 (0.847) | −0.12 (0.669) | 0.708 |
| Foundation year | 50 | 0.99 (0.948) | −0.11 (0.007) | −0.18 (0.339) | −0.15 (0.377) | −0.11 (0.670) | 0.844 |
| Business and management only, all participants | 9 | 0.30 (0.007) | – | – | – | – | – |
| Business and management only, each participant excluded in turn | 8 | 0.19–0.36 (≤ 0.025) | – | – | – | – | – |
| Computer science only | 22 | 0.83 (0.364) | – | – | – | – | – |
| Computer science and business and management combined | 31 | 0.59 (0.012) | – | – | – | – | – |

Accuracy: logistic GEE on all responses (exchangeable correlation, clustered by participant), adjusted for difficulty and the remaining programs. Response time, valence, arousal and confidence: insight minus analysis difference (b) for correct responses from linear mixed-effects models with route × accuracy, difficulty and the remaining programs, random participant intercepts, and participant-specific slopes for route, accuracy and their interaction. Route × confidence: logistic GEE with confidence, route, their interaction and difficulty, as in the main analysis. Lower valence values denote more pleasant states; higher arousal values denote higher arousal. Lower rows: analyses of the named students only, with accuracy modeled by logistic GEE adjusted for difficulty, as in the per-program analysis; the leave-one-out row gives the range across nine fits, each excluding one participant; –, not computed. Abbreviations: GEE, generalized estimating equations; OR, odds ratio; b, unstandardized coefficient; ms, milliseconds.

#### Pilot-sized samples

In pilot-sized samples of 15 participants, the median odds ratio was 1.98 (central 95% of samples, 1.54–2.43) for psychology students, 0.97 (0.51–1.68) for the full sample, and 0.60 (0.33–1.02) for the other programs. A significant insight advantage appeared in 97.4%, 3.2%, and 0.0% of samples, respectively (Supplementary Fig. 7). As the psychology sets were drawn from only 19 students, they share most of their members and show the consistency of the effect in this population, not independent replications.

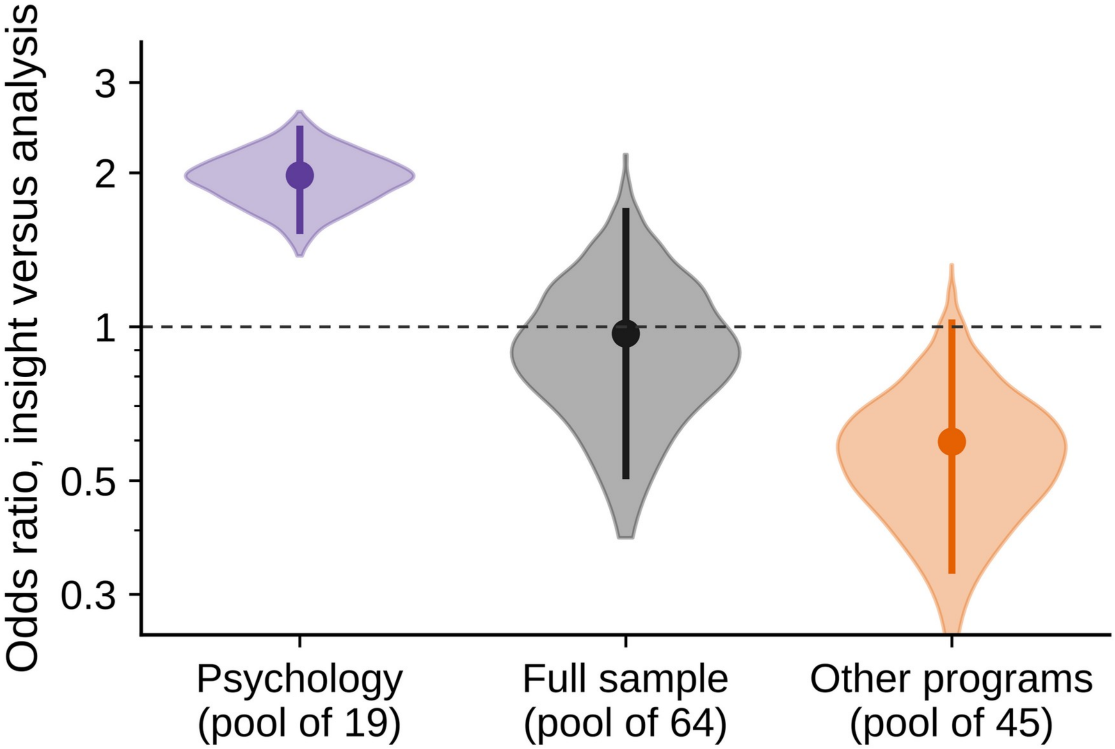


**Supplementary Fig. 7 | Insight accuracy advantage in pilot-sized samples.** Distribution of the odds ratio (OR) for insight versus analysis (logistic generalized estimating equations adjusted for difficulty) in 1,000 random sets of 15 participants drawn from the 19 psychology students (purple), the full sample of 64 participants (black), and the 45 students of the other programs (orange). Points show medians and vertical lines the central 95% of sets; the dashed line marks equal accuracy. A significant insight advantage (OR > 1, $P < 0.05$) appeared in 97.4% of the psychology sets, 3.2% of the full-sample sets, and 0.0% of the sets from the other programs. Sets drawn from the 19 psychology students share most of their members and are not independent replications.

### Supplementary Discussion

#### Validity of the route reports

Three observations suggest that participants used the route labels meaningfully. First, correct insight solutions were faster than correct analytic solutions, as in previous studies, and more pleasant solutions were more often labeled as insight (Figs. 2b and 3b; Supplementary Fig. 3)[19–21]. Faster solutions were more often labeled as insight for both errors and correct responses, and 67.4% of responses provided within 3 s were reported as insight, as expected for solutions that emerge suddenly (main text, Results and Methods). Second, participants monitored their accuracy: confidence ratings distinguished correct responses from errors (AUROC 0.83–0.84; Fig. 4c), and each participant’s rate of insight reports remained consistent across the task (split-half reliability, 0.81). Third, each problem’s observed difficulty corresponded with its normative difficulty ($\rho = 0.49$), and accuracy followed the normative sequence of easy, medium, and hard problems (Fig. 3a). Accuracy was lower than the norms for easy and medium problems (main text, Methods). The high error rate is consistent with the free-response format, as participants could type any candidate word within the 15-s window, whereas the norms report the proportion of problems solved[4]. Errors carried lower confidence than correct responses, and restricting the analysis to confident responses did not alter the comparison between routes (Supplementary Table 7). Foundation year students had the lowest accuracy (2.1%; Fig. 7a), consistent with the verbal demands of the task. Excluding them did not change the main results, and insight was not more accurate than analysis in any subset that excluded a single program (Supplementary Table 12). The physiological accuracy effect is independent of the route reports. We repeated the familiarization trials until each participant understood the task (main text, Methods). As the classic profile appeared only among psychology students, students of other disciplines may weigh the feeling of insight differently, a mechanism that future studies can test (main text, Discussion).

##### Planned change scores

Neither EDA nor ECG changes distinguished the routes, predicted the route at the trial level, or reliably distinguished correct responses from errors (Fig. 2h, i). The only program-specific ECG difference, for errors of foundation year students, had no corresponding EDA effect (Supplementary Fig. 6). These null results do not rule out autonomic involvement in insight. Averaging over the trial relative to a pre-trial baseline reduces sensitivity to brief phasic responses time-locked to the solution[14,22]. The planned ECG variable was the mean raw signal, not heart rate or heart-rate variability, which have been linked to creative problem solving[23]. The response-specific analysis, recommended for electrodermal measurement[1], complements these measures (main text, Discussion).

#### Supplementary Methods

##### Language criterion

Compound remote associate (CRA) problems rely on lexical knowledge and associative networks specific to the language of testing, requiring the collection of normative data for each language separately[4,24]. We restricted eligibility for the present study, which used English materials, to students with native or native-like English proficiency. Before enrollment, each student completed a screening questionnaire on nationality and language background to determine whether English was their native language or whether they were bilingual. Most participants were native English speakers raised in English-speaking countries, such as the United Kingdom and the United States. A minority were bilingual individuals who had acquired English early in life through upbringing or family background, rather than as a foreign language learned exclusively at school.

Constructor University is an English-medium international institution with a diverse student body representing many countries. Program differences in accuracy persisted after adjusting for age and sex (Supplementary Table 11). As CRA problems depend on the language of testing[4,24], part of these differences may reflect the verbal nature of the task rather than insight itself, a question for future studies (main text, Discussion).

##### Signal-detection analysis of metacognition

Type-2 receiver operating characteristic (ROC) analysis asks how well a graded cue separates correct responses from errors[12,25]. For each participant and route, we ranked responses by the cue and computed the type-2 AUROC. An AUROC of 0.5 denotes chance and 1.0 perfect separation. The index is non-parametric and independent of the overall tendency to give high or low ratings. Model-based measures such as meta-$d'$ require a two-alternative type-1 decision with known stimulus classes. Free-response remote associate problems do not provide such a decision; the type-2 AUROC is the appropriate index. We applied the same procedure to response time (faster responses treated as correct), valence and arousal (lower ratings treated as correct), and EDA and ECG change (larger changes treated as correct).

##### Difficulty-level analyses

We estimated route effects on accuracy with logistic GEE[26] within each difficulty level, adjusted for program. We estimated route effects on response time, confidence, valence, and arousal for correct responses with linear mixed-effects models that included route, difficulty, their interaction, and program, with participant-specific route slopes. We Holm-corrected P values across the three levels[27]. We tested the route × difficulty interaction for accuracy with a Wald test. We fitted all models in Python with statsmodels[28].

##### Robustness of individual differences

We bootstrapped Spearman correlations by resampling participants (5,000 resamples; percentile intervals). We tested cross-level interactions between route and standardized participant-level insight frequency or mean confidence with a trial-level logistic GEE adjusted for difficulty and program. A variational Bayes mixed logistic model included participant-specific intercepts and route slopes. We computed split-half reliability from odd and even trials and corrected it with the Spearman–Brown formula. A permutation null shuffled route labels across each participant’s responded trials (10,000 permutations). This preserved each participant’s insight rate, accuracy, and trial counts but removed any link between route and accuracy. The null distribution shows the correlations expected from sampling noise in the difference scores alone (two-sided tests).

##### Response-specific physiological analysis

The planned EDA and ECG change scores (main text, Methods) compared signal levels at fixed time points and reflect tonic drift and responses elicited by task events. Following recommendations from the Society for Psychophysiological Research[1,15], we reanalyzed the raw recordings using event-related measures. We added this analysis after the planned analyses, which are reported unchanged.

We obtained trial events from the digital marker channels recorded with the physiological signals (problem onset, response, and end of the response window). We linked each analyzed trial to its hardware event by its position in the E-Prime log. For all recordings, the markers matched the E-Prime trials one-to-one, and marker latencies agreed with the recorded response times within 51 ms (median 23 ms). This procedure yielded 3,555 trials from 63 participants with usable recordings, of which 2,931 had a response.

We down-sampled skin conductance to 20 Hz and cleaned it with an open-source Python toolbox for physiological signal processing (NeuroKit2 0.3.0)[29]; we read raw BIOPAC files with bioread 2025.05.02 in Python 3.13. We defined SCR amplitude as the maximum of the cleaned signal 1–4 s after the event minus its minimum in the first second after the event; we set negative values to zero. For the amplitude models, we log-transformed amplitudes as $\ln(1 + 10 \times \text{amplitude in µS})$ to reduce skew. We scored SCR occurrence using minimum-amplitude criteria of 0.01, 0.02, and 0.05 µS[1]. We scored SCRs after problem onset and after the response.

We computed heart rate from the raw ECG rather than the online heart-rate channel. We resampled the ECG to 250 Hz, cleaned it, and detected R peaks with the same toolbox. Of the two signal polarities, we retained the one yielding the larger number of plausible beats (40–180 beats per minute). We removed beats whose interval deviated by more than 25% from the running median, and interpolated heart rate at 10 Hz. The heart-rate response was the mean over 0–4 s after the event minus the mean over the preceding 1 s, limited to ±30 beats per minute. We excluded six participants with fewer than 70% valid beats, leaving 2,688 response trials from 57 participants.

We band-pass filtered frontalis and zygomaticus electromyography (EMG) signals (20–450 Hz) and expressed them as root mean square in 50-ms bins. The EMG response was the mean over 0–2 s after the event minus the mean over the preceding 1 s, z-scored within participants. Zygomaticus recordings were usable for 53 participants.

We analyzed SCR amplitude, heart rate, and EMG responses with linear mixed-effects models, with route (insight versus analysis), accuracy, and trial number as fixed effects, random participant intercepts, and uncorrelated participant slopes for route and accuracy; we removed slope terms whose variance was estimated as zero11. We analyzed SCR occurrence with a logistic GEE clustered by participant (exchangeable correlation)[26]. We tested habituation as the effect of trial number. All models converged. To test whether these effects differed between academic programs, we fitted the same models separately for each program and Holm-corrected the route and accuracy effects across the four programs. We then tested route × program and accuracy × program interactions with likelihood-ratio tests in models of all participants.

#### Bayes factors and pilot-sized samples

**Full Bayesian models.** We modeled the accuracy of each response with Bayesian mixed logistic models fitted with brms 2.20.4 and Stan (rstan 2.32.5) in R 4.3.3[30,31]. For response $i$ of participant $j$ to triplet $k$,

$$\text{logit } \Pr(y_{ijk} = 1) = \beta_0 + \beta_R R_{ijk} + \beta_{\mathrm{D}}' D_{ijk} + u_{0\mathrm{j}} + u_{1\mathrm{j}} R_{ijk} + w_k, \quad (1)$$

$$u_{0\mathrm{j}} \sim \mathrm{N}(0, \sigma_0^2), \quad u_{1\mathrm{j}} \sim \mathrm{N}(0, \sigma_1^2), \quad w_k \sim \mathrm{N}(0, \sigma_w^2), \quad (2)$$

$$\beta_R \sim \mathrm{N}(0, s^2) \text{ with } s \in \{0.5, 1, 2\}, \quad \beta_{\mathrm{D}} \sim \mathrm{N}(0, 1), \quad \beta_0 \sim \text{Student-}t_3(0, 2.5), \quad \sigma \sim \text{Exponential}(1), \quad (3)$$

$$\mathrm{BF}_{01} = p(\beta_R = 0 \mid y) / p(\beta_R = 0), \quad \mathrm{BF}_{10} = 1/\mathrm{BF}_{01}. \quad (4)$$

In these equations, $R_{ijk}$ codes the route (−0.5, analysis; 0.5, insight), and $\exp(\beta_R)$ is the odds ratio of insight versus analysis; $D_{ijk}$ are sum-coded difficulty levels; $u_{0\mathrm{j}}$ and $u_{1\mathrm{j}}$ are uncorrelated participant intercepts and route slopes; and $w_k$ are triplet intercepts, as in the BIC models below. The three priors on $\beta_R$ represent narrow, medium, and wide expectations about the route effect; with $s = 1$, 95% of the prior mass lies between odds ratios of 0.14 and 7.1. Equation (4) is the Savage–Dickey density ratio: the posterior density of $\beta_R$ at zero divided by its prior density at zero[32]. Each model ran four chains of 3,000 iterations, including 1,000 warm-up iterations. All $\hat{\mathrm{R}}$ values were $\leq 1.01$, bulk effective sample sizes were $\geq 627$, and one of the 12 models had a single divergent transition. All three priors were applied to the full sample, the psychology students, and all programs except psychology; single programs other than psychology were fitted with the medium prior.

**BIC approximation.** For comparison, we approximated Bayes factors from the BIC of two mixed logistic models of accuracy among responses, one with and one without solution route, each with difficulty as a fixed effect, crossed random intercepts for participants and triplets, and participant-specific route slopes (lme4 1.1-35 in R 4.3.3)[3,33]; we fitted models with random intercepts only in addition: $BF_{01} = \exp[(\text{BIC with route} - \text{BIC without route})/2]$[2]. $BF_{01} > 1$ favors the absence of a route effect, and $BF_{10} = 1/BF_{01}$ favors a route effect; larger values indicate stronger evidence. We fitted the same models within each academic program and for all programs except psychology. The BIC approximation implies a unit-information prior, which is wide for a logistic coefficient and favors the absence of an effect more than the priors of the full models[2]. For the pilot-sized samples, we drew 1,000 random sets of 15 participants without replacement from the full sample, the 19 psychology students, and the 45 students in the other programs. In each set, a logistic GEE of accuracy on route and difficulty (exchangeable working correlation, participant clusters) gave the odds ratio for insight versus analysis. We counted a set as showing an insight advantage when this odds ratio exceeded 1 with $P < 0.05$.
